# A dendritic, biophysical substrate for gamma-generating circuitry to control the gain of layer 5 pyramidal neurons

**DOI:** 10.64898/2026.12.02.770851

**Authors:** Steven P. Brandt, Michelle M. McCarthy, Nancy J. Kopell

## Abstract

Perception is thought to require the conversion of sensory input into neural dynamics that can propagate beyond local circuits and influence behavior. Layer 5 pyramidal cells (L5PCs) are considered a major substrate for this conversion because their somatic bursts can be effectively broadcast to downstream targets, and calcium spikes generated in their apical dendrites are a key gain mechanism for converting sensory drive into those bursts. Yet it remains unclear how continuous synaptic bombardment shapes apical calcium-spike dynamics over time, and which apical excitation–inhibition timing motifs most effectively sustain burst-producing calcium spikes over perceptual timescales. Using an established L5PC biophysical model driven by naturalistic synaptic input, we found that apical calcium spikes lasting ∼25ms or longer most reliably produced somatic bursts. We then used this duration criterion to screen excitation–inhibition input motifs targeted to the apical dendrites, finding that pyramidal–interneuron network gamma (PING)-like timing, in which excitation is followed by short-lag inhibition and recurs at gamma-range intervals, maximized the density of burst-producing calcium spikes over time. This effectiveness arose from the close alignment of PING timing with apical dendritic current dynamics. The synchrony of PING inputs further helped to sustain repeated calcium spiking by concentrating inputs away from dendritic calcium spike refractory periods. We found that apical PING increased L5PC gain most strongly for temporally sparse inputs, promoted downstream NMDA-dependent burst propagation, and selectively recruited assemblies of interconnected L5PCs. These results identify apical dendrites as a biophysical substrate through which gamma-structured dynamics can regulate L5PC gain, bias burst propagation, and shape distributed cortical activity patterns relevant to perception.

## Introduction

Perception arises when sensory inputs are transformed into patterns of neural activity that can extend beyond local processing and influence distributed brain networks and behavior^1–3^. At the level of primary sensory cortex, this transformation is organized around layer 5 pyramidal cells (L5PCs), which integrate convergent inputs across their basal and apical dendrites and convert them into a bursting pattern of spikes capable of broadcasting widely within corticocortical and thalamocortical loops^2,4–6^. Within individual L5PCs, integration is functionally asymmetric, with basal-targeting inputs supplying a major substrate for incoming sensory drive while apical-targeting inputs regulate the gain with which that drive is converted into bursting^4^. Central to understanding how perception arises, then, is understanding which patterns of inputs to L5PC apical dendrites most effectively regulate gain and thereby control the conversion of sensory drive into widely propagated bursts.

A large body of work *in vitro* has shown that gain regulation within single L5PCs is mediated by the unique biophysics of their apical dendrites^4,7,8^. Whereas basal and perisomatic inputs support primarily regular spiking, inputs to the distal dendrites can recruit regenerative calcium plateau potentials (or “calcium spikes”) within the apical “hot-zone,” a subset of the apical trunk and tuft dendrites highly enriched in voltage-gated calcium channels^4^. Calcium spikes originating in the hot-zone can strongly depolarize the soma, lower the spiking threshold, and convert otherwise modest basal drive into a high-frequency bursting output^4,7,8^.

The importance of L5PC bursting arises in part because this pattern of activity can propagate through recurrent circuits with unusually high effectiveness. Presynaptic L5PC bursts preferentially engage basal dendritic NMDA spikes in postsynaptic L5PCs, and even a pair of closely spaced action potentials (i.e., a 2-spike burst) can be sufficient to engage this nonlinear basal dendritic mechanism^9,10^. Once recruited, basal NMDA spikes can in turn promote postsynaptic burst output, triggering burst propagation in which upstream L5PC bursting begets downstream L5PC bursting throughout recurrently-connected cell assemblies^9,10^. Thus, apical calcium spiking in a single L5PC can translate single-cell gain into circuit-level amplification: by biasing somatic output into even a two-spike burst, calcium spikes help promote the somatic output pattern that downstream L5PC basal dendrites are specialized to decode and propagate throughout L5PC assemblies.

This mechanistic framework has been established largely in slice preparations, where apical gain has understandably been characterized using simplified patterns of activation^4,8,11^. Such approaches have been indispensable for defining the nonlinear coupling between apical calcium spiking and somatic burst output, but they leave open how the same nonlinearities are potentially engaged by the continuously-evolving, spatiotemporally-structured synaptic barrages that reach L5PC dendrites in intact cortex^12^. *In vivo*, the L5PC hot-zone receives ongoing excitatory and inhibitory synaptic input, such that the timing, synchrony, or often oscillating organization of inputs may determine whether apical depolarization remains subthreshold, evokes a single regenerative calcium spike, or enters a more sustained depolarized state that converts basal drive into bursting^12–14^. This issue is especially salient for rhythmic activity in superficial cortex, which organizes apical excitation and inhibition into repeating motifs and is also well-correlated with perceptual behavior^15–17^. Recent connectomic analysis from our group provides anatomical support for this possibility, showing that canonical gamma (i.e., 40 Hz) circuitry in L2/3 directly innervates the L5PC hot-zone^18^. A key remaining question we address in this study, therefore, is which apical inputs most effectively engage hot-zone nonlinearities so as to shape calcium spiking and burst generation under more realistic cortical conditions.

Biophysical modeling of L5PCs has developed through a mature lineage of morphologically-detailed and data-constrained models, originating with Hay and colleagues^19^ and iteratively refined by several independent groups^20–25^. These models make explicit the nonlinear conductances that generate calcium spikes and enable precise causal manipulations of synaptic input patterns that remain experimentally inaccessible, thereby providing a principled framework for linking the temporal structure of realistic *in vivo* synaptic input to the burst output of L5PCs^19,21,23^. Previous L5PC modeling studies have examined calcium-spike modulation^21–23^ and inhibition-only rhythmic input^26,27^, and their analyses have focused primarily on individual calcium-spike events. To our knowledge, no prior study has specifically tested how the fine timing of interacting hot-zone excitation and inhibition controls calcium spiking on perceptually-relevant timescales of hundreds of milliseconds^3^.

In this study, we use biophysical modeling to identify which features of apical calcium spikes best drive somatic bursting under naturalistic synaptic bombardment, showing that calcium spikes on the order of ∼25ms are sufficient to drive bursting output. We further show that the pyramidal-interneuron gamma (PING)^28^ excitation-inhibition input motif is extraordinarily effective at driving calcium spiking in the L5PC apical hot-zone, and we show that this effectiveness emerges from the interaction of PING-like input timing with the intrinsic currents of the L5PC apical dendrite. More specifically, the competition between the inward L-type calcium current (Ca_L_) and the outward M-current (I_m_), which primarily govern calcium spike dynamics in the hot-zone, creates phase-specific windows for excitatory and inhibitory inputs to have distinctly constructive effects, and these windows are closely matched to canonical PING timing. We further show that the benefits of PING to dendritic calcium spiking extend across repeated input cycles in a synchrony-dependent manner, and that repeated engagement of electrogenic calcium spikes increases the somatic response to basal inputs and enhances recruitment of recurrently connected L5PC assemblies. In this way, gamma-structured apical inputs can help transform sensory drive into a pattern of bursts that can extend beyond local processing and influence distributed brain networks. Taken together, these findings provide a mechanistic account of how the temporal structure of gamma circuit dynamics, long implicated in perception, can regulate dendrite-to-soma gain, bias burst recruitment, and shape the transition from afferent sensory drive to propagated bursts that support perceptually-guided behavior.

## Results

### Naturalistic bombardment reveals a duration-based threshold for burst-producing calcium spikes

Before asking which apical input patterns most effectively engage L5PC calcium electrogenesis, we first confirmed that our implementation of the established multicompartment L5PC model^19–23^ reproduced the core functional consequences of canonical apical calcium spiking observed *in vitro*^4,8,10,11^. Using controlled current-injection assays to evoke canonical hot-zone calcium spikes and probe their effects on somatic excitability (see Supplementary Methods), we found that hot-zone-initiated calcium spikes propagated as a traveling wave along the apical trunk toward the soma, reduced the somatic drive required for spiking, and created a brief temporal window in which basal input was amplified at the soma (Fig. S1).

We then asked what forms of apical calcium spiking arose when the model was driven by more naturalistic synaptic bombardment (see Supplementary Methods). Naturalistic excitatory and inhibitory synaptic input to the apical and basal dendritic trees generated hot-zone calcium spikes with considerable variability in their overall waveform and associated somatic spiking (Fig. 1A). To characterize this variability, we used unsupervised clustering to group apical calcium spikes by duration, amplitude, and waveform shape (Supplementary Methods). Representative waveforms from the six resulting groups (Fig. S2A) ranged from brief events with low plateau amplitudes to larger, more sustained calcium spikes (Fig. 1B). This prompted us to ask if there was any relationship between the different calcium spike subclasses and somatic output. Subclasses that produced zero or one somatic spike were preferentially segregated from burst-producing calcium spikes, defined here as those producing two or more somatic spikes (Fig. S2B). We next asked which features of an individual apical calcium spike best predicted how many somatic spikes accompanied it. We fit Poisson regression models using calcium-spike duration, amplitude, and waveform shape, alone and in combination, and tested their predictions on simulations held out from fitting (Fig. S2C, Supplementary Methods). To measure what each feature group contributed beyond the other two, we compared the regression that used all three groups with versions that omitted one group at a time. Omitting duration produced the largest drop in predictive performance (Fig. S2D).

**Figure 1.**
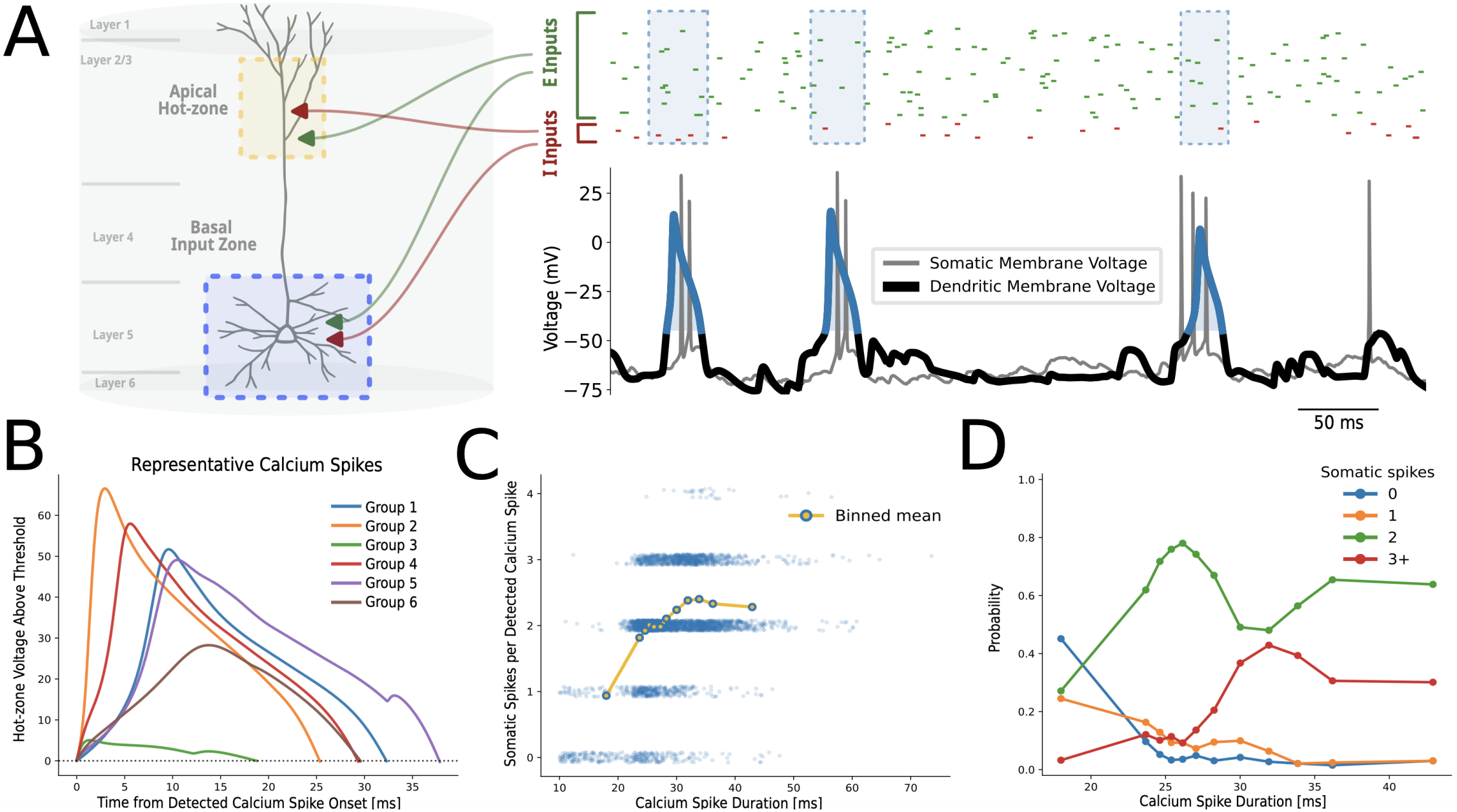
Longer apical calcium spikes are more often accompanied by somatic bursts. **(A)** A model layer 5 pyramidal cell receives excitatory (green) and inhibitory (red) inputs at the apical hot zone and basal dendrites. The raster shows input times. Simultaneous dendritic (black) and somatic (gray) recordings allow each apical calcium spike (blue) to be measured alongside the number of somatic spikes that accompany it. **(B)** Representative waveforms from six groups, aligned at calcium-spike onset and shown as voltage above threshold. **(C)** Somatic spike count versus calcium-spike duration. Each point is one apical event. The line shows the binned mean. **(D)** Probability of observing zero, one, two, or three or more somatic spikes at each duration. Events lasting about 25 ms or longer were usually accompanied by at least two somatic spikes.

Having identified duration as the calcium-spike feature with the largest contribution to somatic output, we next examined the duration-output relationship more directly. Mean somatic spike count increased approximately linearly with calcium-spike duration across the shorter-to-intermediate range and began to saturate in the mid-20 ms range. At longer durations, mean somatic spike count increased more slowly and eventually declined (Fig. 1C). The distribution of somatic output classes showed the same pattern: brief calcium spikes were associated primarily with zero or one somatic spike, whereas longer calcium spikes were increasingly associated with two-spike and 3+-spike responses (Fig. 1D). Although this relationship does not necessarily suggest a sharp physiological cutoff, calcium spikes in the mid-20s ms range marked the transition into burst-producing output, with two-spike responses peaking near this range and longer calcium spikes increasingly producing 3+-spike responses (Fig. 1D, green and red traces). Because a two-spike somatic burst represents the minimal burst class capable of engaging downstream basal NMDA-dependent burst propagation^9^, we adopted a 25 ms duration as an operational criterion for functionally relevant calcium spikes in subsequent analyses. Together, these results show that the duration of a naturalistic apical calcium spike primarily determines whether it produces bursting somatic output.

### A repeating PING-like input motif maximizes the production of functional calcium spiking over time

As mentioned in the Introduction, the behavioral and cortical dynamics most relevant to perception unfold over extended temporal windows lasting hundreds of milliseconds^3^. Accordingly, apical calcium spiking should be understood in terms of input dynamics that occur over comparable timescales. Having established that calcium spikes lasting at least 25 ms mark the transition into burst-producing somatic output, we next asked which apical input motifs could generate and sustain 25+ ms calcium spikes over perceptual timescales. Because the naturalistic simulations contained heterogeneous and uncontrolled local patterns of excitation and inhibition, we used a more controlled hot-zone motif screen in which a subset of apical synaptic contacts was organized into a repeating excitation–inhibition sequence while ongoing basal and apical background drive was retained (Fig. 2). We varied the frequency of apical excitatory volleys and the lag between each excitatory volley and the inhibitory volley that followed it (Fig. 2A). For each combination, we first identified apical calcium plateaus lasting at least 25 ms. We then measured how much of the stimulation period these plateaus occupied (Fig. 2B) and how many occurred per second. To identify the optimal excitatory frequency, we compared the highest mean calcium-spike rate attained at each frequency across inhibitory lags (Fig. 2C). We then held the excitatory frequency at 42 Hz, where the rate peaked, and examined how the rate varied with inhibitory lag (Fig. 2D). Example voltage traces show how these two input timing parameters shaped apical calcium dynamics (Fig. 2E).

**Figure 2.**
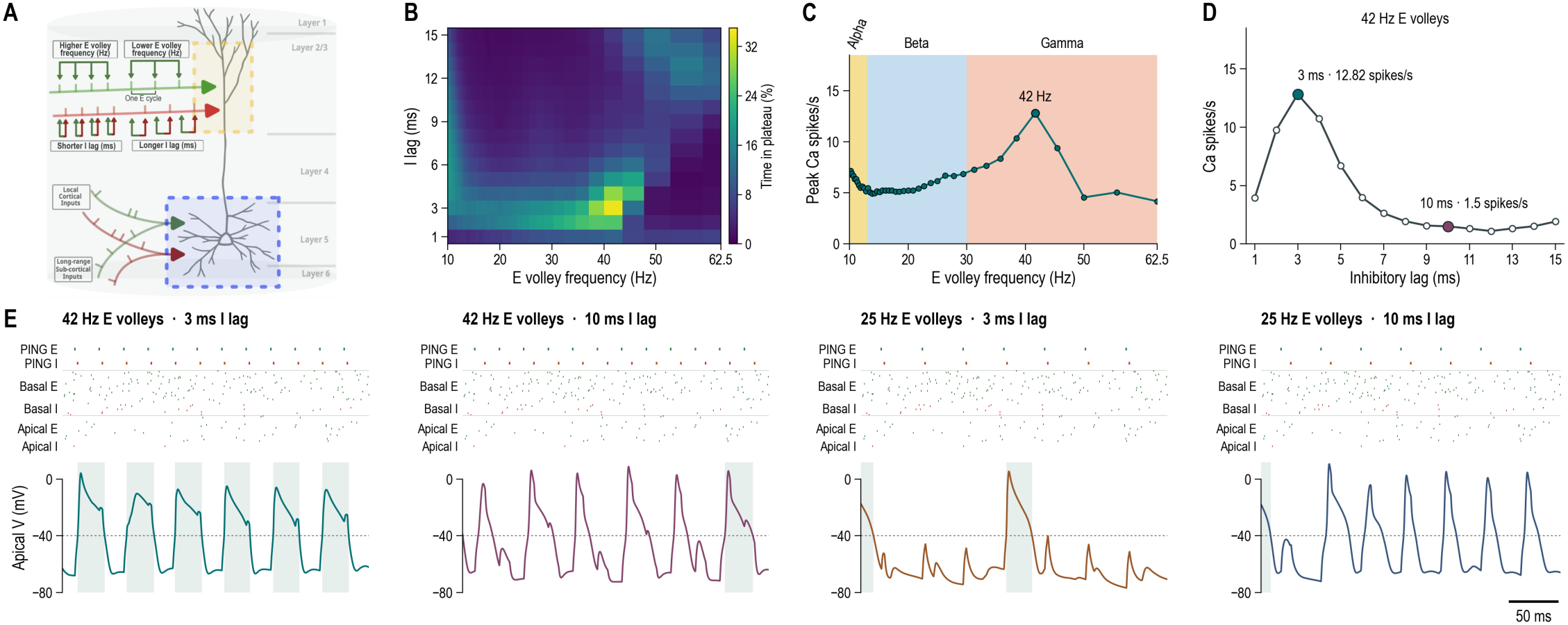
Apical calcium spiking peaks at 42 Hz with a 3 ms inhibitory lag. **(A)** Schematic of the two timing variables varied in the sweep. The spacing between successive apical excitatory volleys (green) sets their frequency. Inhibitory lag is the delay from each excitatory volley to its corresponding inhibitory volley (red). Local cortical and long-range subcortical inputs target the basal dendrites. **(B)** Percentage of the stimulus spent in apical calcium plateaus lasting at least 25 ms, by excitatory volley frequency and inhibitory lag. **(C)** Highest mean plateau rate across lags at each frequency. Shading marks the alpha, beta, and gamma bands. **(D)** At 42 Hz, the rate peaks at 12.82 plateaus/s at a 3 ms lag and falls to 1.50/s at 10 ms. B–D summarize 1 s of stimulation across 100 paired backgrounds. **(E)** Input rasters and apical voltage at 42 and 25 Hz, each at 3 and 10 ms lag, from the same 180–480 ms interval after stimulation onset (seed 4). At 42 Hz with a 3 ms lag, six successive plateaus began on alternating excitatory volleys. Shading marks detected plateaus. The dotted line marks −40 mV.

To our surprise, the timing sweep revealed a sharp resonance in sustained apical calcium spiking. Plateaus occupied roughly one-third of the stimulation period when excitatory volleys recurred at 42 Hz and inhibition followed 3 ms later, the highest occupancy in the sweep (Fig. 2B). The resonance was clearest in the plateau rate. Even when each frequency was evaluated at its most effective inhibitory lag, the rate peaked sharply at 42 Hz and fell off at both lower and higher frequencies (Fig. 2C). At 42 Hz, the rate also peaked sharply at a 3 ms inhibitory lag, falling from 12.8 plateaus/s at 3 ms to 1.5 plateaus/s at 10 ms (Fig. 2D). Across a range of excitatory and inhibitory volley sizes, the plateau rate still peaked near 40 Hz when inhibition followed excitation by a few milliseconds (Fig. S3). The apical voltage traces in Fig. 2E show how this timing preference played out from one excitatory volley to the next. At 42 Hz with a 3 ms lag, a sustained calcium plateau began on every other excitatory volley, producing six successive plateaus in the example trace. With the same excitatory volleys and background inputs, lengthening the lag to 10 ms yielded just one plateau onset in the same 300 ms window (Fig. 2E, second from left). The sweep thus identified a strongly preferred motif in which gamma-frequency excitation is followed within a few milliseconds by inhibition, the characteristic timing of PING-like dynamics (Fig. 3A) implicated in perceptual processing and attention^15,28–30^. We next asked what biophysical properties of the apical hot zone give rise to this resonance.

**Figure 3.**
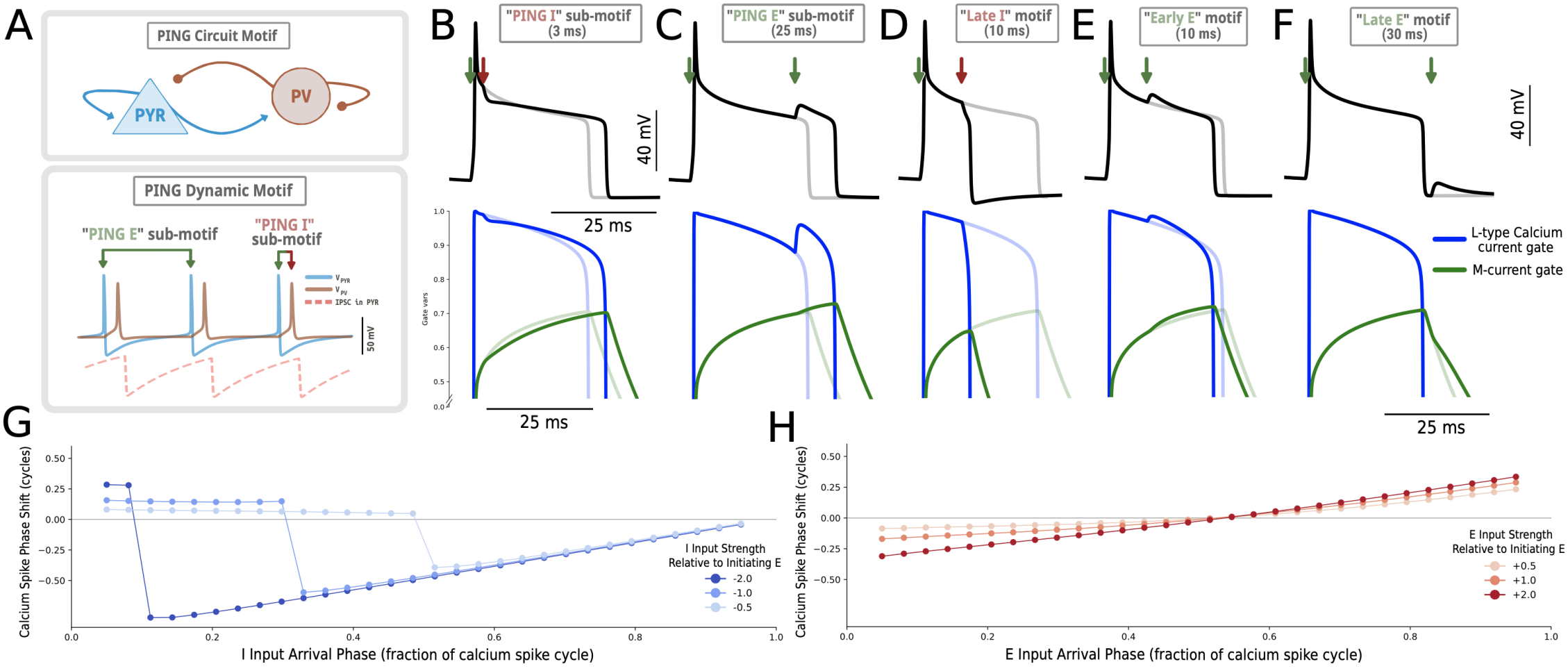
The timing of inhibition and excitation determines whether an apical calcium spike shortens or lengthens. **(A)** The pyramidal–interneuron network gamma (PING) circuit (top) gives rise to the two timing intervals marked below. One spans excitation to inhibition within a cycle. The other spans successive excitatory volleys. The simulations test how the arrival time of inhibition or renewed excitation affects the duration of an apical calcium spike. **(B–F)** Voltage (black), L-type calcium-channel activation (blue), and M-current activation (green) after an input delivered at the indicated delay from the initiating excitation. Faint traces show the response to the initiating excitation alone. Inhibition at 3 ms **(B)** and excitation at 25 ms **(C)** prolong the plateau. Inhibition or excitation at 10 ms **(D, E)** shortens it. Excitation at 30 ms **(F)** arrives after collapse. **(G, H)** Shift in calcium-spike duration versus input arrival phase for three inhibitory **(G)** and three excitatory **(H)** strengths. Positive shifts indicate later collapse.

### The timescales of PING-like inputs engage dendritic calcium and M-currents to strengthen functional calcium spiking

Sustained apical calcium plateaus occurred most frequently when excitatory volleys recurred at 42 Hz and inhibition followed each volley by 3 ms (Fig. 2). To determine why this particular timing structure was so biophysically privileged, we turned to a reduced, single-compartment hot-zone model^23^ containing only the inward L-type calcium current, outward M-current, and passive leak current. Our use of this model was motivated by our own full-model analyses showing that the calcium and M-currents dominated the calcium spike and produced the largest plateau-duration changes when selectively silenced (Fig. S4A–D; see Supplementary Methods), thus allowing us to isolate and analyze only the most essential currents underlying an apical calcium spike (Fig. 3).

To investigate the resonance discovered in Fig. 2, we decomposed the canonical PING motif into two temporally distinct sub-motifs—an early inhibitory lag component, which we termed “PING_I_“, and a later recurring excitatory component, which we termed “PING_E_ “ (Fig. 3A). We call inhibition ‘early’ because it follows the excitatory volley that initiates the calcium spike, and excitation ‘late’ because the next cycle’s excitatory volley arrives late in that same spike. We tested these inputs separately in the reduced model and found that each prolonged the calcium spike by differentially engaging the two currents. Inhibition arriving 3 ms after the initiating excitation preferentially slowed the buildup of M-current activation, delaying plateau collapse (Fig. 3B, green trace). A second excitatory input arriving after 25 ms preferentially boosted L-type calcium-channel activation just as it was declining, extending the plateau even after the outward M-current had risen (Fig. 3C, blue trace). Thus, early inhibition prolonged the plateau by slowing the buildup of an outward current, whereas recurring excitation prolonged it by renewing the inward calcium drive. The timing that prolonged individual plateaus in the reduced model also favored sustained calcium spiking in the full model, where 42 Hz excitation with a 3 ms inhibitory lag drove a plateau on every other excitatory volley (Fig. 2E).

The same approach also clarified why non-PING motifs are suboptimal. Inhibitory inputs arriving after the M-current gate had already risen substantially, such that its effect was now dominated by a loss of calcium support, led to an immediate and early collapse of the spike (Fig. 3D). Lengthening the inhibitory lag from 3 to 10 ms thus cut short the plateau in the reduced model and disrupted repeated calcium spiking in the full model, where the same 42 Hz excitatory volleys yielded one plateau instead of six over the same 300 ms window (Fig. 2E). “Early” excitatory inputs, arriving while the M-current trajectory was still developing, accelerated the hyperpolarizing M-current (which is depolarization-activated) and shortened the spike (Fig. 3E). Lastly, even later excitatory inputs arriving after the calcium spike had already finished contributed nothing to prolongation (Fig. 3F). Thus, the advantage of PING-like timing arises from the sign- and phase-dependence of the hot-zone’s intrinsic Ca_L_ –I_m_ trajectory: inhibition is constructive only when it arrives early enough to preferentially restrain M-current buildup, whereas excitation is constructive later, when it can preferentially reinforce a calcium plateau approaching collapse.

We then sought to generalize these exemplar motifs by treating the calcium spike as a cycle from onset to offset and computing phase-response curves (PRCs) across a range of input phases and strengths. Early inhibition prolonged the calcium spike, with stronger inhibition narrowing the window for prolongation. Beyond that window, inhibition advanced collapse, with the largest advance just after the transition and progressively smaller advances as the spike approached its natural end (Fig. 3G). Excitatory inputs showed the complementary structure: early excitation shortened the cycle, whereas later excitation delayed collapse, with larger positive phase shifts at stronger amplitudes (Fig. 3H). Collectively, these results show that short-lag inhibition strengthens calcium spikes because it lands in the early constructive window for restraining M-current buildup, and later-phase excitation lands in the later constructive window for reinforcing calcium drive near the calcium spike’s end, a PRC structure that was largely preserved when we varied calcium- and M-current conductances or the M-gate time constant (Fig. S5A–F).

### Dendritic calcium spikes exhibit refractory periods that are shortened by PING inhibition

In Fig. 3, the early inhibitory and late excitatory sub-motifs of PING were analyzed in isolation and each was shown to benefit the duration of an ongoing calcium spike. We next asked whether combining them into the full E→I→E→I sequence confers an additional benefit over the extended timescales relevant for repeated calcium-spike generation. Following PING_E_, we found that the final PING_I_ actively terminated the calcium spike, but only after the preceding excitation had already prolonged it into the functionally useful duration regime (Fig. 4A). This final inhibitory input also accelerated the recovery of the hyperpolarizing M-current gate, which began returning toward baseline earlier in the full E→I→E→I sequence than in the E→I→E sequence lacking the final inhibition (Fig. 4A). This faster recovery was evident in two related ways. First, the M-current gate reached the same recovery level nearly 10 ms later in the E→I→E sequence (Fig. 4B). This captures the combined effect of the longer calcium spike and the delayed M-current reset. Second, even after isolating the recovery phase itself, the final inhibitory input still shortened the time required for the M-current gate to return toward baseline by ∼2.7 ms (or ∼10% of the recovery time, Fig. 4B). Together, these results suggested that the hot-zone might not become immediately re-excitable after a calcium spike, but instead proceeds through an interval shaped by the slow reset of the M-current.

**Figure 4.**
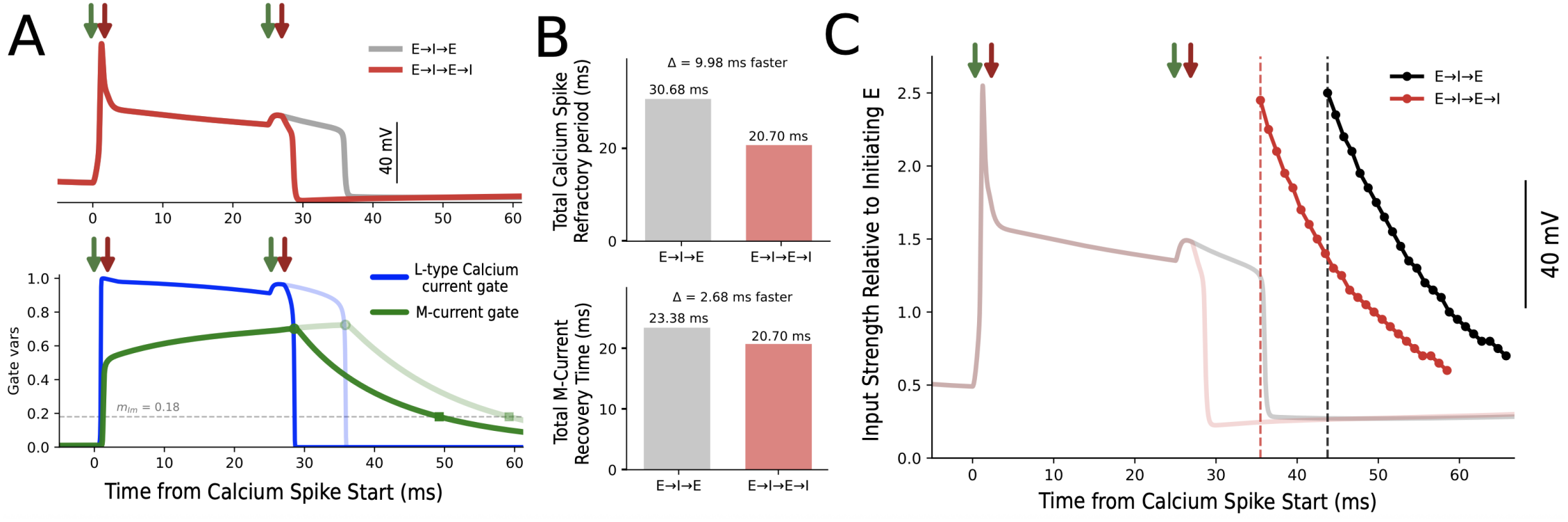
A final inhibitory input shortens the calcium-spike refractory period. **(A)** Apical voltage during an excitatory–inhibitory–excitatory sequence (gray) and with a final inhibitory input added (red). The final input ends the plateau earlier. Below, L-type calcium-channel activation (blue) and M-current activation (green) are shown for both sequences. The dashed line marks the M-current recovery threshold. **(B)** The final inhibition shortens the total refractory period by 9.98 ms (top) and the interval from peak M-current activation to recovery by 2.68 ms (bottom). **(C)** Minimum excitatory input needed to evoke a second calcium spike, relative to the input that evoked the first. The red curve shows that re-excitation is possible earlier after the final inhibition. For each sequence, the dashed vertical line marks the earliest time at which any of the tested input strengths evoked a second calcium spike.

We therefore asked whether dendritic calcium spikes exhibit a genuine refractory period and whether the final inhibitory component of the full PING sequence helps to shorten it. To quantify functional recovery, we delivered an excitatory test input at progressively later delays after the first calcium spike and measured the input strength required to trigger a second calcium spike (Fig. 4C). Under the E→I→E sequence, the re-excitation threshold remained elevated for an extended period before gradually relaxing, consistent with a substantial refractory period. Adding the final inhibitory pulse shifted this threshold-recovery curve leftward, reducing both the earliest time at which a second calcium spike could be re-evoked and the relative input strength required to do so (Fig. 4C). Taken together, these results reveal that dendritic calcium-spike generation passes through a genuine refractory period after each spike, and that the final inhibitory input of a full PING cycle actively shortens that interval by curtailing the calcium spike and accelerating M-current reset.

### Synchrony, a hallmark of PING, confers additional benefit to repeated calcium spiking over time

The previous section showed that repeated calcium-spike generation is constrained by a refractory period set in part by slow M-current reset. That result immediately suggests that the temporal precision of recurring inputs should matter, because any excitatory inputs arriving during refractory phases would be less effective. We therefore asked whether synchrony, a hallmark feature of PING^28^, provides a secondary advantage for repeated calcium spiking over time. To isolate this question, we took the full PING-like sequence and progressively desynchronized each excitatory and inhibitory input by adding temporal jitter to its constituent sub-motifs while keeping overall input drive magnitude fixed (Fig. 5A–D). As burst jitter increased, repeated calcium spiking degraded from a regular pattern of one calcium spike every other excitatory volley to skipped cycles and prolonged subthreshold intervals, and the downward reset of the M-current gate became visibly extended (Fig. 5A–D).

**Figure 5.**
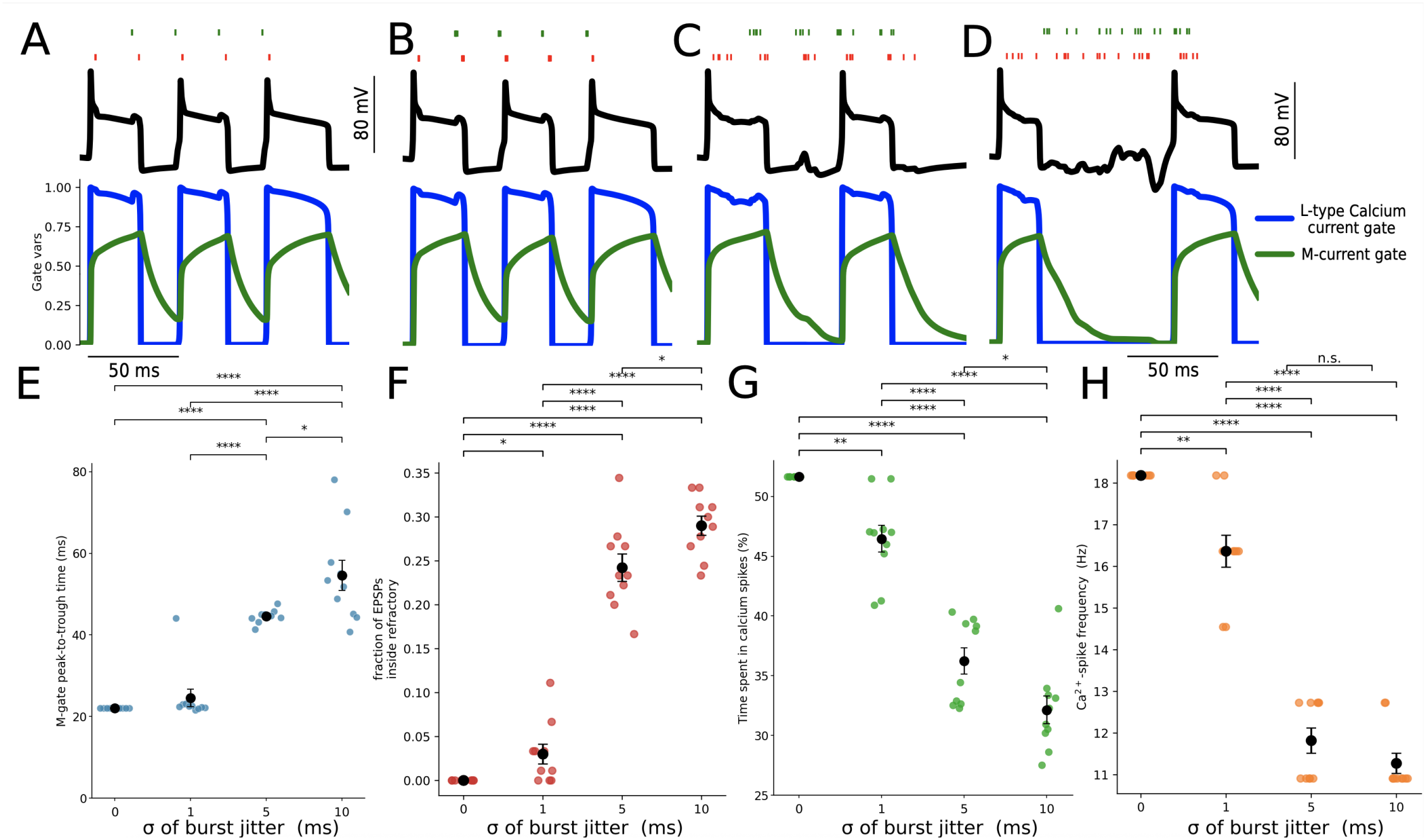
Synchronous volleys sustain repeated apical calcium spiking. **(A–D)** Excitatory (green) and inhibitory (red) arrival times above apical voltage (black), L-type calcium-channel activation (blue), and M-current activation (green). Within-volley jitter increases from 0 to 1, 5, and 10 ms from left to right. **(E)** Time from peak M-current activation during the first calcium spike to its lowest point before the next spike. Brackets show Holm-adjusted significance (* p < 0.05, **** p < 0.0001). **(F)** Fraction of excitatory inputs arriving during the refractory period. **(G)** Percentage of recording time spent in calcium spikes, which fell from 51.7% without jitter to 32.1% at 10 ms jitter. **(H)** Calcium-spike frequency. Colored points show individual trials. Black points and error bars show means ± SEM.

This effect generalized over many trials. The time from peak M-current gate activation during the first calcium spike to its lowest point before the next spike increased from 22.1 ms without jitter to 54.6 ms at 10 ms jitter (Fig. 5E). At the same time, increasing jitter increased the fraction of excitatory inputs that arrived during refractory periods, causing a growing portion of excitatory inputs to be functionally wasted (Fig. 5F). These changes propagated directly to calcium-spike output. The percentage of recording time spent in calcium spikes fell from 51.7% without jitter to 32.1% at 10 ms jitter, a relative decrease of approximately 38% (Fig. 5G), and calcium-spike frequency fell from approximately 18 Hz to approximately 11 Hz over the same range (Fig. 5H). When we jittered excitatory and inhibitory volleys separately, calcium-spike frequency began to fall at lower jitter levels for excitation than for inhibition, but both conditions sustained approximately 13 spikes/s even at 15 ms jitter (Fig. S5G–H). Thus, synchrony represents a second major advantage provided by the PING motif over extended timescales. By concentrating excitatory and inhibitory inputs, it shortens the time from peak M-current activation to the trough before the next spike, minimizes refractory waste, and sustains repeated calcium spiking over time.

### Apical PING preferentially amplifies basal inputs that are weaker and sparser

Having identified PING as a dendritic input motif that effectively sustains functional calcium spiking, we next asked whether apical PING changes how inputs to the L5PC basal dendrites (i.e., sensory drive) are converted into somatic output. We therefore returned to the full, multicompartment L5PC model and compared paired simulations in which the same basal synaptic input pattern was delivered while the apical hot-zone received either synchronous PING or the same motif with 10 ms jitter within both the excitatory and inhibitory volleys (Fig. 6A). Both conditions delivered the same amount of apical excitation and inhibition at 38 Hz, with inhibition centered 3 ms after excitation, allowing us to isolate the effect of synchrony within each volley. Under synchronous PING, 24.5% of basal excitatory inputs arrived within the first 25 ms after the onset of an apical calcium plateau, compared with 6.9% under jittered PING (Fig. 6B). The somatic peak rises following those inputs totaled 81.5 mV under synchronous PING versus 14.7 mV under jittered PING per 100 basal excitatory arrivals over the full simulation (Fig. 6C). The total somatic depolarization driven by apical calcium spikes was 109.6 mV under synchronous PING versus 30.9 mV under jittered PING over one second of stimulation (Fig. 6D). Synchronous PING also produced more apical calcium spikes (9.64 versus 2.83 per second, Fig. 6D inset). Thus, synchronous apical PING created more opportunities for the same basal inputs to arrive during early calcium plateaus, and those inputs were accompanied by a larger somatic response.

**Figure 6.**
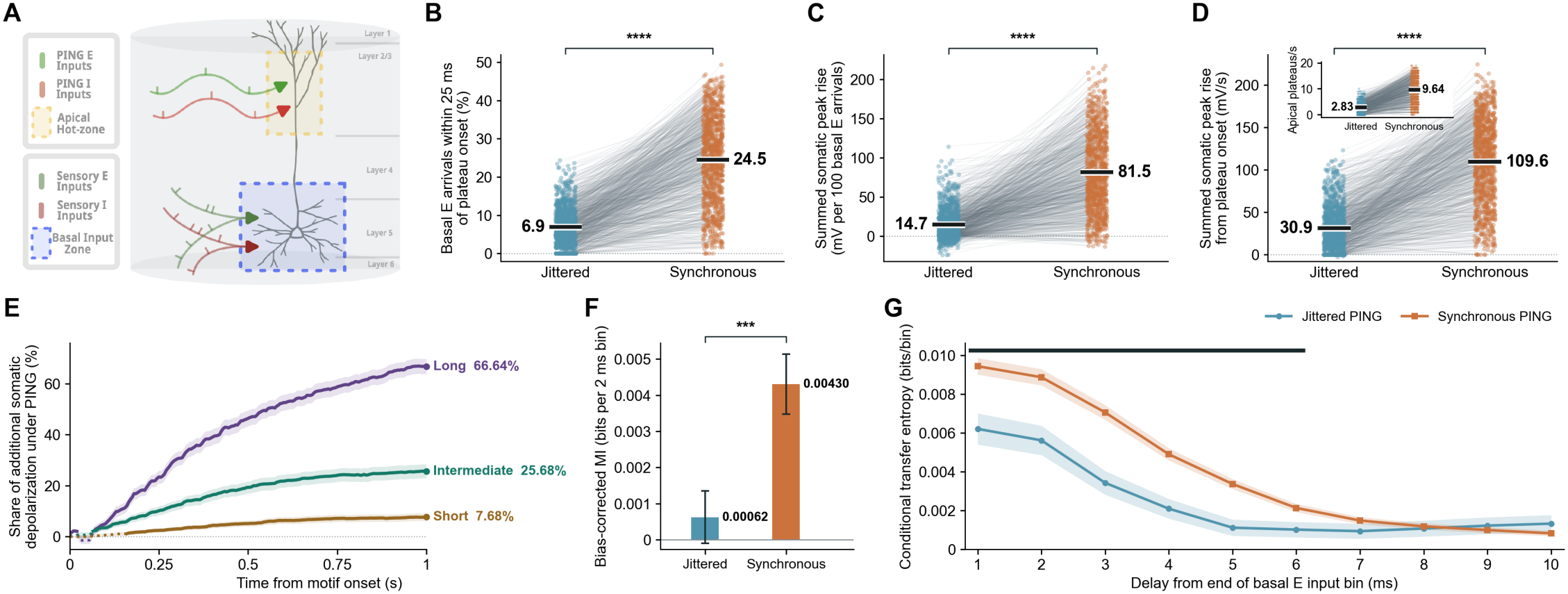
Apical PING preferentially amplifies basal inputs that are weaker and sparser. **(A)** Apical volleys target the calcium hot zone (yellow box), and sensory inputs target the basal dendrites (blue box). Paired recordings use the same basal inputs and 38 Hz apical motif, with inhibition centered 3 ms after excitation. Inputs within each excitatory and inhibitory volley arrive together (synchronous PING) or with 10 ms jitter (jittered PING). **(B)** Percentage of basal excitatory arrivals in the first 25 ms after apical plateau onset. **(C)** Summed somatic peak rises following those arrivals, expressed per 100 basal excitatory arrivals over the full recording. Responses with a somatic spike in either recording within 10 ms were excluded. **(D)** Somatic peak rise measured once per plateau with spikes masked and summed per second. The inset shows plateaus per second. Lines in B–D connect paired recordings (**** p < 0.0001, Holm-adjusted paired t-tests). **(E)** Share of the full-second difference between synchronous and jittered PING in summed somatic peak rise contributed by inputs following long, intermediate, or short gaps since the preceding basal excitatory arrival. Solid segments mark times when the simultaneous 95% confidence interval for the paired difference excludes zero. **(F)** Mutual information between basal input presence in a 2 ms bin and the subsequent 0–20 ms somatic peak rise (*** p < 0.001, paired label-swap p = 0.0001). **(G)** Transfer entropy from basal input to somatic voltage at delays of 1–10 ms. F and G use the same plateau-onset windows as B. The black bar marks the delays at which transfer entropy was higher under synchronous PING (1–6 ms, adjusted p < 0.05). B–F use 1,000 paired seeds and G uses 8,000.

Those averages, however, did not reveal whether PING simply scaled all basal inputs or preferentially boosted inputs that arrived after little recent basal activity. To test this, we grouped basal inputs arriving within the first 25 ms of an apical plateau according to whether they followed a long, intermediate, or short gap since the preceding excitatory input anywhere on the basal dendrites, and compared the somatic depolarization evoked under synchronous versus jittered apical PING. By 100 ms, the long-gap group showed the largest enhancement, followed by the intermediate- and short-gap groups, and this separation widened over the recording. Over the full second, inputs following long gaps accounted for 66.6% of the additional somatic depolarization under synchronous relative to jittered PING, compared with 25.7% for intermediate gaps and 7.7% for short gaps (Fig. 6E). Collectively, these results indicate that basal inputs arriving after the longest quiet intervals contributed most to the enhanced somatic response under PING.

Having established that apical PING enhanced the somatic response to basal excitation, with inputs following long gaps contributing most to that increase, we next asked whether the somatic voltage also carried more information about basal input arrivals. We examined the first 25 ms after each apical calcium plateau began. Within that period, we compared moments when a basal excitatory input arrived with moments when none arrived. For each, we measured how far the somatic voltage rose above baseline. Under synchronous PING, the size of that rise was more strongly associated with whether a basal input had arrived, as reflected in significantly higher mutual information than under jittered PING (Fig. 6F). We again compared moments with and without a basal excitatory input, this time measuring the voltage at the soma 1–10 ms later. At each delay, we accounted for the starting voltage at the soma, whether it had been rising, and the phase of the apical input cycle. We then measured how much additional information the presence or absence of a basal input provided about the later somatic voltage. This additional information, called transfer entropy, was significantly greater under synchronous PING at delays of 1–6 ms (Fig. 6G). These results, together, suggest that under synchronous PING, the arrival of a basal input is more closely tied to what the somatic voltage does in the next few milliseconds.

### Apical PING drives selective cell assembly activation via basal NMDA-mediated burst propagation

The perceptual relevance of apical PING depends on whether it can shape activity at the level of recurrent L5PC assemblies. This assembly-level framing is motivated by recent *in vivo* work showing that optogenetic recruitment of cortical assemblies can elicit stimulus-specific perceptual behavior, with L5PC assemblies being especially effective^3^. We therefore asked whether apical PING could bias recurrent L5PC recruitment through the basal NMDA burst-propagation pathway introduced above. In this framework, presynaptic L5PC bursts are preferentially decoded by basal NMDA spikes in postsynaptic L5PCs (Fig. S6), and those NMDA spikes can in turn promote postsynaptic burst output. We therefore embedded the apical PING mechanism into a two-cell burst-propagation assay and asked whether PING-induced bursting in an upstream L5PC would increase basal NMDA-spike recruitment in a downstream L5PC (Fig. 7A). In this assay, the recorded spike train of the upstream cell drove synaptic input to the basal dendrites of the downstream cell. As in Fig. 6, we compared synchronous and jittered apical PING while holding the amount of excitation and inhibition and the mean lag between them fixed. Synchronous PING significantly increased upstream somatic bursting, with a median rate of 4 bursts/s under jittered PING and 5 bursts/s under synchronous PING (Fig. 7B). This was accompanied by a significant increase in downstream basal NMDA spiking, with median rates of 4 and 5 spikes/s, respectively (Fig. 7C). Thus, apical PING can initiate the first step of a burst-propagation loop by converting apical timing structure into upstream burst output that is then decoded by downstream basal dendrites.

**Figure 7.**
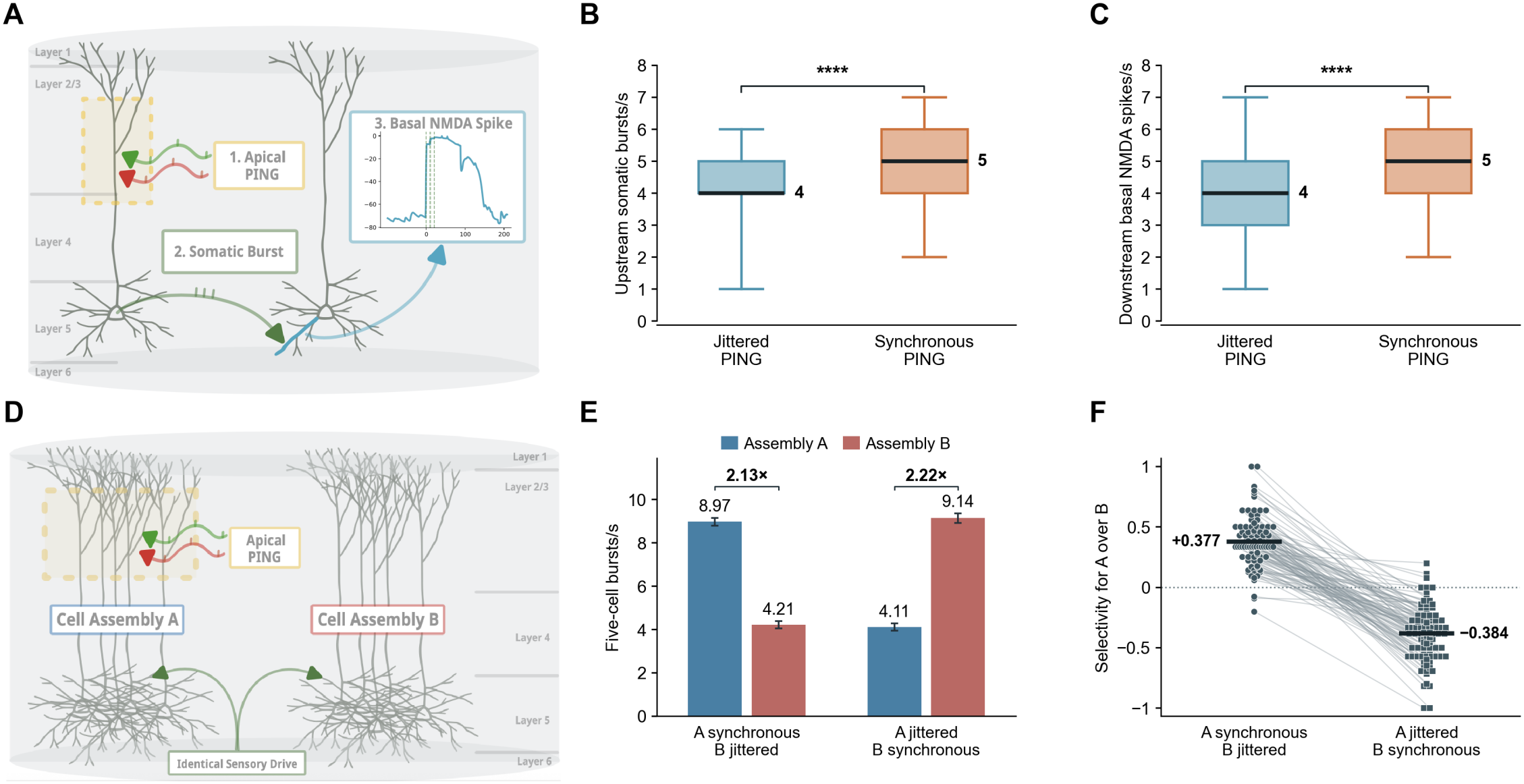
Apical PING increases downstream NMDA spiking and favors bursting in the targeted assembly. **(A)** The upstream pyramidal cell receives apical input (1) and projects to the basal dendrites of a second cell. This circuit tests whether changing synchrony within the apical volleys alters upstream somatic bursting (2) and downstream basal NMDA spiking (3, inset). **(B, C)** Upstream somatic bursts/s **(B)** and downstream basal NMDA spikes/s **(C)** during seconds 1–2 after motif onset in 100 paired simulations. Both conditions use 38 Hz volleys with inhibition centered 3 ms after excitation. Jittered PING introduces 10 ms jitter within both volleys. Box labels give medians. **** indicates p < 0.0001 in two-sided paired t-tests. **(D)** Two five-cell assemblies receive identical basal sensory drive. Assembly A (shown) or assembly B receives synchronous PING and the other receives jittered PING. The assignments are then reversed. **(E)** Full-assembly burst rates during seconds 1–2 when A or B receives synchronous PING. All five cells must begin a burst within 50 ms of the first. Bars show means ± SEM across 100 networks. **(F)** Selectivity for A over B reverses when synchronous PING switches assemblies. Each line connects the two assignments for one network. Black bars show mean selectivity, (rate A − rate B)/(rate A + rate B).

We next asked whether the same mechanism could bias activity between two recurrent (i.e., all-to-all connected, see Supplementary Methods), non-interacting L5PC assemblies receiving matched basal input. We simulated two L5PC assemblies in parallel and gave one assembly synchronous apical PING and the other jittered PING, then reversed the assignment (Fig. 7D). When A received synchronous PING and B received jittered PING, all five cells burst together just over twice as often in A as in B (8.97 versus 4.21 bursts/s). Switching synchronous PING to assembly B reversed the pattern, with 9.14 bursts/s in B versus 4.11 in A (Fig. 7E). To further quantify which assembly was favored in each network, we expressed the difference between A’s and B’s burst rates as a fraction of their combined rate. Equal rates give a selectivity of zero. If A bursts twice for every burst in B, its lead is one burst out of three, giving a selectivity of +⅓. Mean selectivity shifted from +0.377 when A received synchronous PING to −0.384 when B received synchronous PING (Fig. 7F). Together, these results extend the single-cell mechanism into an assembly-level motif: apical PING promotes L5PC bursting, those bursts recruit basal NMDA-mediated propagation in recurrent partners, and the assembly receiving synchronous apical PING is selectively amplified.

## Discussion

In this study, we asked how temporally structured excitatory and inhibitory inputs to the apical dendrites of L5PCs regulate the conversion of sensory basal input into burst-producing cortical output. Using a morphologically-detailed biophysical model under naturalistic synaptic bombardment, we first found that duration is the primary calcium spike feature linked to somatic bursting: mean somatic output increased with calcium-spike duration before saturating in the burst-producing regime, and calcium spikes lasting approximately 25 ms or longer reliably produced two or more somatic spikes. Because a two-spike burst is the minimal burst class capable of engaging downstream basal NMDA-dependent burst propagation^9^, we adopted this duration range as an operational criterion for functionally relevant calcium spikes. We then showed that this regime is produced most effectively by gamma-timescale, PING-like excitation–inhibition motifs, in which excitation is followed rapidly by inhibition and recurs at intervals in the mid-20-ms range.

Mechanistically, the effectiveness of this motif arose from a close match between PING-like input timing and the intrinsic current dynamics of the apical hot-zone. Early inhibition restrained buildup of the outward M-current, whereas later excitation reinforced calcium-dependent depolarization near the point at which the plateau would otherwise end. The final inhibitory component of the full PING sequence then shortened the refractory period, allowing repeated calcium spikes to occur more efficiently across successive cycles. We further found that synchrony, a hallmark of PING, improved repeated calcium spiking by concentrating excitation and inhibition into the windows in which they were most effective. In the full multicompartment model, even with the volley frequency and mean E–I lag held fixed, synchronous apical PING increased basal-to-soma gain, preferentially amplified temporally sparse basal inputs, and favored recruitment of the assembly receiving synchronous input through basal NMDA-dependent burst propagation. Together, these results identify the L5PC apical hot-zone as a biophysical substrate through which gamma-structured superficial activity can regulate dendritic calcium spiking, bias burst recruitment, and shape the propagation of cortical activity relevant to perception.

### Converging anatomical and biophysical substrates for gamma control of the L5PC hot-zone

Historically, studies of superficial gamma and studies of apical electrogenesis in L5PCs have advanced in parallel^4,15^. This separation has always followed naturally from a prevailing anatomical division of labor in which basket cells are classically regarded as perisomatic inhibitors, and distal apical control is thought to be mediated primarily by long-range corticocortical input, higher-order thalamic input, and classical dendrite-targeting interneuron classes^11,14,31,32^. However, a recent study from our group^18^ substantially challenges this framework. Using the open-source MICrONS V1 electron microscopy connectome^33^, we found that both layer 2/3 pyramidal neurons and layer 2/3 basket cells, which together comprise the canonical PING microcircuit, showed direct synaptic access to the hot-zone of L5PCs^18^. This pathway was present for both major layer 5 projection classes and was especially prominent for extratelencephalic projection neurons^18^, the projection subclass most strongly associated with perceptually relevant cortical output as well as bursting^34^. Our anatomical analysis further showed that many of these hot-zone-targeting L2/3 pyramidal and basket cells were reciprocally connected, placing the canonical gamma anatomical motif in direct synaptic contact with the compartment that governs dendritic electrogenesis and burst recruitment^18^.

The present study addresses the complementary question of functional connectivity. Anatomical access matters insofar as the arriving inputs can engage the intrinsic dynamics of the hot-zone in a functionally consequential way. Our modeling results suggest that canonical gamma/PING-like excitation-inhibition motifs are unusually effective at doing exactly this. Apical PING inputs preferentially generate the forms of calcium spiking whose duration and density over longer timescales most strongly bias the neuron towards a bursting output. Taken together, these two studies support a broader framework in which canonical superficial gamma can regulate canonical L5PC bursting by acting directly on the primary electrogenic compartment of L5PC dendrites. They also extend the classical emphasis on long-range corticocortical and higher-order thalamic control of apical dendrites^4,11,32^ by adding a local, within-cortex route through which gamma-associated superficial circuit dynamics^17^, long a hallmark of attention and perception studies^15,28–30,35^, can influence hot-zone excitability and bursting output.

### Moving beyond single-event calcium spiking: hot-zone electrogenesis over longer timescales, dendritic refractory periods, and bursts that beget bursts

Influential accounts of L5PC dendritic function have centered on the calcium spike as a discrete, associative event through which coincident apical and basal drive gains near immediate access to burst output and global broadcast^2,4^. That framework has been extraordinarily productive and remains central to how L5PCs are understood. Nevertheless, the present results support a broader temporal framing in which calcium spiking can participate in a more flexible dynamical regime whose expression varies continuously with local network conditions and over longer timescales. Depending on those conditions, the hot-zone may remain quiescent, generate an isolated calcium event, or re-engage repeatedly across several input cycles, with corresponding variation in the number and temporal packing of both dendritic calcium spikes and somatic bursts.

This broader temporal framing follows naturally from the intrinsic dynamics of the apical hot-zone. Calcium spike duration is governed primarily by the evolving balance between the inward L-type calcium current and the slower outward M-current (Fig. 3), and this dynamic interaction also determines when the hot-zone is prepared to support renewed regenerative calcium spiking (Fig. 4A–C). After a calcium spike subsides, I_m_ remains elevated and leaves the hot-zone in a state of significantly reduced susceptibility to re-entry (Fig. 4A–C). The L5PC apical dendrites therefore exhibit what is effectively a refractory period, carried largely by slow I_m_ reset. Much like the familiar refractory period of somatic spiking, this interval governs when regenerative activity can recur, both at the level of hot-zone calcium electrogenesis and the somatic bursts it recruits. Simply increasing the rate of excitatory drive to the apical hot zone will not yield a proportionate increase in calcium spike rate. Inputs that arrive before I_m_ has relaxed sufficiently fall into a reduced-gain epoch and contribute little (or nothing) to renewed electrogenesis, whereas inputs concentrated into windows of renewed susceptibility can be profoundly effective at sustaining repeated calcium spikes (Fig. 5F–H).

Inhibition also acquires a second, equally-important role in this framework. When appropriately timed, it can actively shorten the refractory interval by repolarizing the apical hot-zone and driving I_m_ back toward baseline more rapidly, thereby preparing the dendrites for renewed regenerative activity (Fig. 4). This point is especially important in the present study, because the PING input motif improves repeated calcium spiking in part through that reset function. Synchrony, too, is an especially important feature of the PING input motif because it determines how efficiently both excitation and inhibition are packed into both constructive and refractory-shortening windows. The functional relevance of a given apical input pattern is thus determined by more than the occurrence of a single calcium spike; it also includes the recurrence efficiency of calcium spiking (i.e., the spacing between successive spikes) and consequently the density of somatic bursts that a given input pattern can support over time.

This perspective adds a temporally extended dimension to the familiar view of the calcium spike as an associative trigger event^4^. At the level of a single neuron, apical electrogenesis emerges as a renewable yet state-constrained gain process (Figs. 2-5). At the level of assemblies, PING-induced apical gain becomes an upstream mechanism for burst propagation, because each somatic burst is also an input pattern specialized for recruiting the next cell^9^ (Fig. 7). In Fig. 7, PING targeted to the apical dendrites increases burst output in an anatomically upstream L5PC. Bursts in the upstream L5PC preferentially recruit basal NMDA spikes in the downstream cell (Fig. 7C), and those NMDA spikes can in turn promote postsynaptic bursting^9,24^. The output of one L5PC therefore becomes the input most capable of eliciting the same output in the next L5PC. In recurrent assemblies, this creates a state-dependent amplification loop. Both assemblies received the same apical rhythm, yet whichever assembly received synchronous PING produced about twice as many five-cell bursts as the assembly receiving jittered PING (Fig. 7E–F). In this way, apical PING can help select which L5PC assembly enters a self-reinforcing burst-propagation regime, while the basal NMDA mechanism supplies the dendritic decoder that allows bursting to beget bursting.

### A common biophysical mechanism can reconcile the opposing functional effects of gamma and alpha/beta dynamics on both perception and Predictive Routing

A final, broader implication of the present mechanism concerns a long-standing gap in the oscillations literature. Across a large and broad body of work, gamma rhythms have been observed alongside enhanced sensory processing, enhanced attention, and increased perceptual access^15,28–30,36–38^. On the other hand, alpha- and beta-frequency dynamics have been most associated with sensory suppression or active inattention^39–42^. This contrast has been documented widely in empirical correlations and causal manipulations across systems neuroscience for decades^17,43,44^, but the field still lacks a coherent physiological mechanism placing the opposing functional signs of different rhythmic inputs onto a common cellular substrate.

Our results suggest that the biophysics of the L5PC apical hot-zone provide such a substrate. The calcium plateau is governed primarily by a competition between the inward L-type calcium current and the slower outward M-current, so the effect of any synaptic input pattern depends on when it arrives relative to the evolving balance between Ca_L_ and I_m_ (Fig. 3). In that sense, the hot-zone reads out the fine temporal structure through a dynamical tug-of-war rather than through net excitation or inhibition alone. Within this framework, the facilitatory sign of gamma becomes mechanistically understandable: PING-like timing engages the Ca_L_ -I_m_ system in a maximally constructive sequence. Early inhibition restrains the buildup of I_m_, while the delayed excitatory phase supports Ca_L_ near the point at which the plateau would otherwise collapse (Fig. 3). The overall result is a more robust calcium spike that is more likely to be 25+ ms in duration and is therefore more likely to evoke a somatic burst. Gamma-associated input timing thus favors inward current dominance at precisely the phases that matter most for dendritic calcium spike generation.

Furthermore, dendritic resonance to PING input extends across cycles. Because recovery is governed chiefly by the decay of I_m_, apical inputs that actively manage this current can improve the conditions for the next regenerative event. PING does precisely this, as the spacing of its final per-cycle inhibitory input contributes to I_m_ reset, and its synchrony concentrates subsequent excitation into the narrower windows in which I_m_ has relaxed sufficiently for productive calcium spike re-entry. The consequence is a highly efficient packing of useful calcium events across time: fewer input spikes arrive during windows of diminished susceptibility, and successive cycles are more likely to sustain the bursting regime. Gamma therefore promotes apical electrogenesis both by ensuring the present spike is sufficiently long and by rapidly resetting the conditions under which the next spike can occur.

Crucially, the same underlying physiology offers a possible mechanistic explanation for why alpha- and beta-like superficial dynamics are often functionally suppressive. Current biophysical circuit models of these rhythms commonly recruit a repeating PYR→PV→SST sequence within each cycle^45,46^. The consequential feature for apical electrogenesis is the later SST inhibitory component. By this point in time during a calcium spike, I_m_ is already elevated enough, so late dendritic inhibition drives the system toward plateau collapse by preferentially reducing calcium-dependent inward support under conditions of (now) strong outward current (similar to Fig. 3D). The earlier PV phase could, in principle, fall into a more permissive window, yet the subsequent SST recruitment lands in the very phase that our analysis identifies as most destructive for calcium spiking (Fig. 3D,G). In that sense, current circuit models of beta/alpha oscillations suggest that SST inhibition falls into the worst possible phase of the Ca_L_ -I_m_ trajectory.

Seen from this perspective, gamma and alpha/beta impose completely opposite functional signs on the same deep-layer gain mechanism. Gamma-like regimes prolong calcium spikes by managing I_m_ early and supporting Ca_L_ late, then sustain re-engagement by actively reducing the I_m_ -governed refractory constraint. Beta/alpha-like PYR→PV→SST cyclical input motifs would, in theory, recruit late dendritic inhibition that collapses the plateau when I_m_ is already too high. The consequences of these contrasting apical input motifs propagate beyond the dendrite itself: input sequences that favor calcium maintenance and efficient re-entry bias burst recruitment, strengthen dendrite-to-soma gain, and promote the assembly-selection pathway described above, whereas inputs that favor plateau collapse or constrain re-entry push the same L5PC assemblies toward suppression. A common apical mechanism may therefore help reconcile the opposing functional roles of gamma and alpha/beta dynamics in perception.

The mechanisms described above also give insight into questions addressed by general theories of Predictive Coding, a set of ideas that seek to explain the origin and importance of signals that appear when there is sensory input that is not expected. In this theory, such input gives rise to error signals that propagate upward. Gabhart et al.^47^ has recently written about issues associated with that version of Predictive Coding. A recent revision of Predictive Coding, called Predictive Routing, suggests an alternative: when a signal is expected, there is a top-down signal that is functionally inhibitory and prevents a strong reaction to the sensory signal; thus, what is seen as an error signal might in some circumstances be a normal reaction and the response to the expected signal is an inhibited one^48^. In the classic Predictive Coding theory, there is no role for brain rhythms, whereas other literature consistently show that gamma is associated with feedforward and excitatory signals^15,28,30^ and beta and alpha are often associated with functionally inhibitory signals^39,44^. Predictive Routing assumes a downward functional inhibition via alpha/beta oscillations but does not provide a mechanism^48^. Our results suggest a cellular mechanism for the functional inhibition proposed by Predictive Routing. Laminar rhythm input regulates whether sensory evidence is routed into burst-based cortical broadcast by controlling L5PC apical gain: alpha/beta-dominated states bias the hot-zone toward calcium-spike suppression, whereas superficial PING/gamma biases it toward calcium-spike (re-)engagement. Therefore, the biophysics of the L5PC hot-zone may also help reconcile the opposing functional roles of gamma and alpha/beta dynamics in the context of Predictive Routing.

A final point concerns the circuit conditions that may switch the cortex between these regimes. Because the suppressive alpha/beta-like sequence depends on SST recruitment, vasoactive intestinal peptide (VIP) interneurons emerge as a natural candidate for toggling the sign of hot-zone control^35,49^. By suppressing SST activity, VIP could remove the late inhibitory phase that is catastrophic for calcium spiking and leave superficial circuitry in a more PV-dominated, PING-permissive configuration. In more recent circuit models that include VIP^50^, gamma states have indeed been linked to this kind of disinhibitory structure.

In summary, the results of this study identify the apical hot-zone of L5PCs as a cellular locus at which the temporal structure of superficial circuit activity is converted into sign-specific control over deep-layer output. By showing how gamma-associated motifs promote productive calcium electrogenesis, and how these effects propagate from dendritic state to burst recruitment and assembly selection, the present work places canonical gamma circuit dynamics, apical biophysics, and L5PC population activity within a common mechanistic framework. In this framework, the question of which circuit dynamics are present locally in sensory cortex may also be a question of which L5PC assemblies are permitted to emerge, amplify, and influence perception.

## Methods

### Biophysical models and simulation framework

Full-cell simulations used a conductance-based model of a thick-tufted L5PC implemented in NEURON, with a reconstructed morphology and active somatic, axonal, basal dendritic, and apical dendritic conductances^19,20^. Somatic voltage was sampled from the soma, and dendritic calcium-spike activity was sampled from compartments of the apical hot-zone, the canonical site of calcium-spike initiation^11^. Excitatory and inhibitory synaptic inputs were implemented using conductance-based AMPA/NMDA and GABAergic synapse models^19^, respectively. In addition to the full multicompartment model, a reduced single-compartment hot-zone model^23^ was used to analyze the intrinsic dynamics underlying the timing effects. Full and reduced model parameters, synaptic kinetics, stimulation protocols, numerical settings, and reproducibility details are provided in the Supplementary Methods.

### Calcium-spike detection, apical motif screening, and reduced-model analyses

Naturalistic calcium-spike analyses were performed by driving the full L5PC model with distributed stochastic excitation and inhibition delivered to both apical and basal dendritic trees. This input pool contained 40 excitatory and 10 inhibitory contacts on the apical tree and 40 excitatory and 10 inhibitory contacts on the basal tree, with presynaptic spike times generated independently for each contact from a Poisson process with a mean rate of 5 Hz for apical contacts and 10 Hz for basal contacts. Each calcium event was assigned an associated somatic-output window, and calcium-event waveforms were characterized by duration, amplitude-related measurements, plateau shape, collapse dynamics, and normalized waveform principal components. Dimensionality reduction, UMAP embedding, and Gaussian-mixture clustering were used to organize calcium-spike waveform diversity without using somatic output as an input to the embedding or clustering. Duration-output analyses and cross-validated Poisson GLM feature-block analyses then quantified which calcium-spike measurements best predicted associated somatic spiking. These analyses identified calcium-spike duration as the measurement most closely linked to burst-producing somatic output, motivating a 25 ms duration criterion for defining functionally relevant calcium spikes in subsequent analyses. Apical motif screening was performed in the full multicompartment model by splitting apical drive into stochastic and scheduled motif components. Each scheduled motif was parameterized by the frequency of excitatory volleys and the lag between each excitatory volley and its paired inhibitory volley. For each combination, we measured the fraction of the stimulation period occupied by apical calcium plateaus lasting at least 25 ms and the number of such plateaus per second. We used a reduced hot-zone model^23^ to test how the timing of excitatory and inhibitory inputs altered calcium-spike duration, when a second calcium spike could be evoked, and how input synchrony affected repeated calcium spiking. These analyses are described in detail in the Supplementary Methods.

### Basal-input transfer, burst propagation, and assembly simulations

Basal-input transfer analyses tested whether PING-timed apical input changed the somatic voltage response to sensory-like basal excitation. Paired full-model simulations delivered matched basal input patterns and matched stochastic apical background input while the scheduled apical motif differed only in synchrony within volleys. Excitatory and inhibitory arrivals were either synchronous or jittered by 10 ms within their respective volleys, with inhibition centered 3 ms after excitation in both conditions. In each condition, we measured the percentage of basal excitatory arrivals that fell within the first 25 ms after an apical plateau began. We expressed the total somatic peak rise following those inputs per 100 basal excitatory arrivals over the full simulation. We also measured the somatic peak rise once per plateau and totaled these rises per second of simulation. To assess the role of basal input timing, we grouped arrivals by the gap since the preceding basal excitatory input and measured each group’s share of the difference between synchronous and jittered PING in depolarization (Fig. 6B–E). Within the same plateau-onset windows, mutual information quantified how well the somatic peak rise distinguished moments with and without a basal input. Transfer entropy quantified how much knowing whether an input had arrived additionally improved prediction of subsequent somatic voltage dynamics, beyond what was predictable from recent somatic voltage and the phase of the apical input cycle (Fig. 6F–G).

Burst-propagation simulations tested whether PING-enhanced upstream bursting could recruit nonlinear basal dendritic events in downstream L5PCs. In two-cell simulations, we replayed the upstream somatic spike trains through AMPA/NMDA contacts on downstream basal dendrites and measured the rates of upstream somatic bursts and downstream basal NMDA spikes (Fig. 7B–C). Assembly simulations embedded the same propagation mechanism into two non-interacting assemblies of five L5PCs each, with matched background input structure and reversed synchronous and jittered PING assignments across conditions. Within each assembly, recurrent propagation was mediated through basal AMPA/NMDA contacts triggered by presynaptic somatic spikes. Cell-level bursts were defined as groups of at least two somatic spikes with short interspike intervals, and a full-assembly burst was counted when all five cells began a burst within 50 ms of the first. For each network and timing assignment, selectivity was calculated as the difference in full-assembly burst rates (A minus B) divided by their combined rate (Fig. 7E–F). Full definitions of event detection, information-theoretic analyses, burst and packet criteria, selectivity metrics, statistical tests, and code availability are provided in the Supplementary Methods.

