## Supplementary Methods and Figures S1-S6 for "A dendritic, biophysical substrate for gamma-generating circuitry to control the gain of layer 5 pyramidal neurons"

### Supplementary Figures:

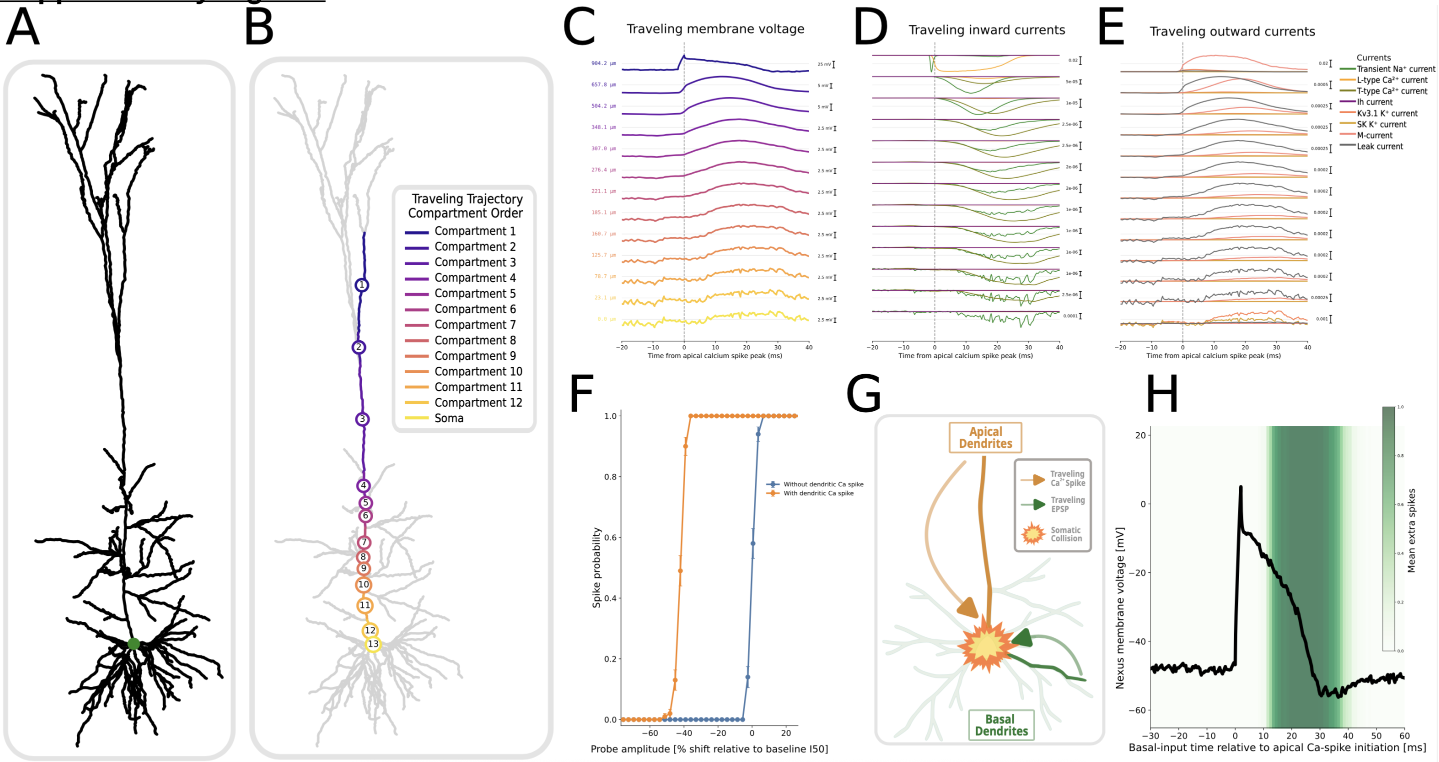



**Supplementary Figure 1. Apical calcium spikes travel toward the soma and transiently increase somatic gain.** (A) Morphology of the multicompartment L5PC model used throughout the study, with the soma marked in green. (B) Apical-to-soma compartment path linking the calcium-spike initiation site to the soma. Compartments are ordered from the hot zone toward the soma. This order is retained in C–E. (C) Hot-zone-initiated calcium spike viewed along the apical-trunk path. Traces in C–E are aligned to the apical calcium spike peak (0 ms). The voltage traces show an inward-traveling depolarizing waveform progressing toward the soma. (D,E) Inward and outward current signatures associated with the traveling calcium spike. Current profiles vary across compartments, indicating that propagation is supported by location-dependent conductance interactions rather than a single invariant current mechanism repeated along the trunk. (F) Somatic input-output function measured with brief somatic current probes delivered with or without an incoming apical calcium spike. Probe amplitudes are expressed relative to the baseline $I_{50}$, defined as the probe amplitude required to evoke somatic spikes on 50% of trials in the absence of an apical calcium spike. The apical calcium spike shifts the curve leftward, reducing the additional somatic drive required for spiking. (G) Schematic of the collision between an inward-traveling apical calcium spike and an ascending basal depolarization. (H) Timing dependence of basal-input amplification. Basal inputs delivered roughly 10–40ms after apical calcium-spike initiation produce enhanced somatic output, with maximal amplification at approximately 20–30ms.

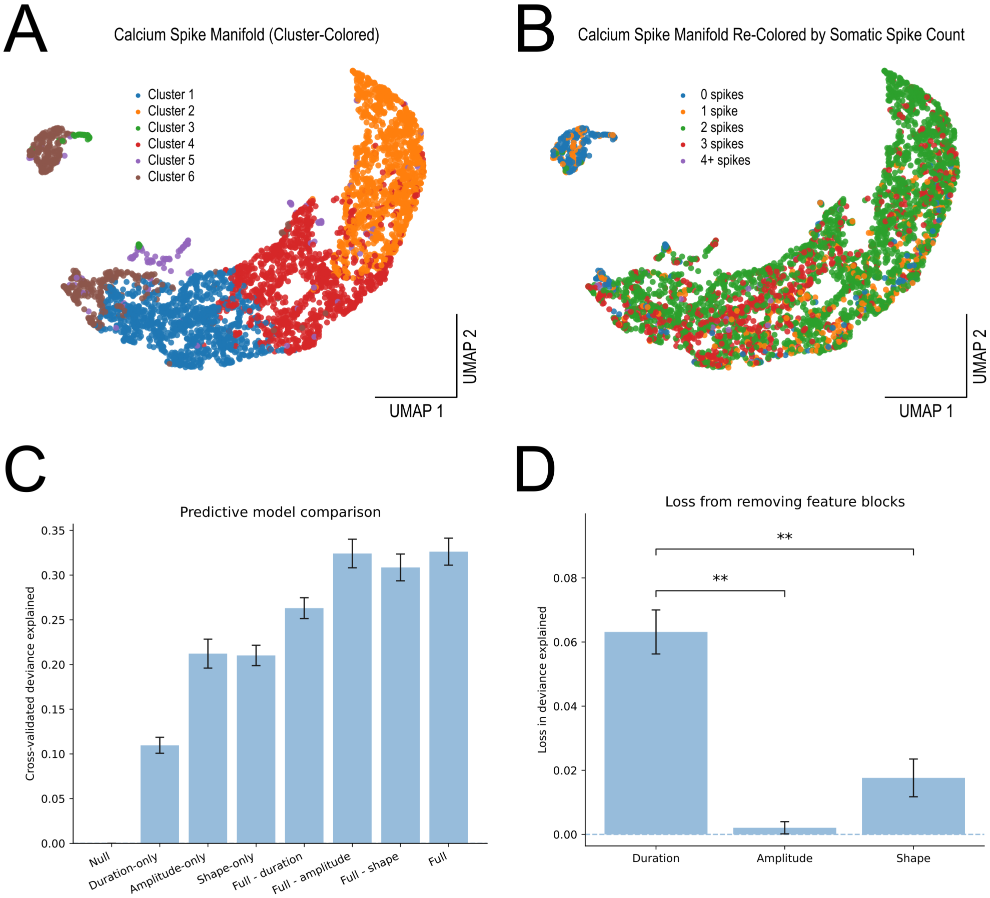


**Supplementary Figure 2. Apical calcium spike waveforms predict somatic spike count.** **(A)** UMAP of 3,981 apical calcium spikes from Figure 1, colored by waveform cluster. **(B)** The same events colored by the number of associated somatic spikes. **(C)** Cross-validated deviance explained by Poisson models using calcium spike duration, amplitude, and shape, alone or in combination. **(D)** Loss of deviance explained when each feature group was omitted. Removing duration reduced deviance explained by 6.3 percentage points, more than removing either amplitude or shape (Holm-adjusted $p = 0.0012$ for both comparisons). ** denotes adjusted $p < 0.01$ in two-sided tests using 4,999 paired seed resamples. Error bars in C and D show the SEM across five folds grouped by simulation seed.

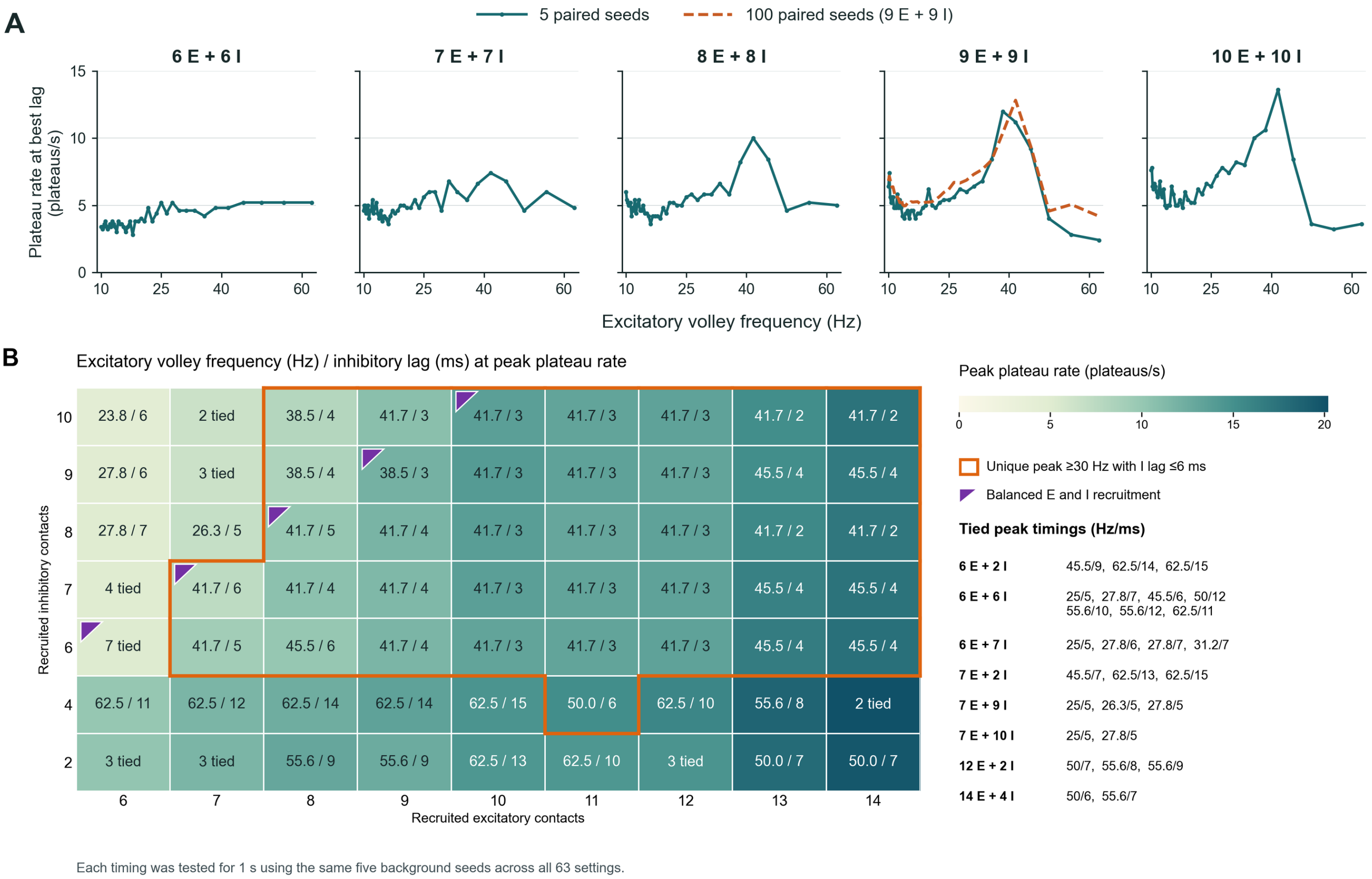


**Supplementary Figure 3. Apical calcium spiking peaks near 40 Hz across a range of excitatory and inhibitory volley sizes.** **(A)** Highest mean plateau rate across inhibitory lags at each excitatory volley frequency for five balanced recruitment settings. Solid curves show the same five background seeds. The dashed curve shows the 100-seed result from Fig. 2 for nine excitatory and nine inhibitory contacts. **(B)** Peak plateau rate (color) and corresponding frequency and lag (labels) for all 63 recruitment settings. The orange outline marks the 38 settings with a unique peak at ≥30 Hz and an inhibitory lag of ≤6 ms. Purple triangles mark the settings in A. Tied peak timings are listed at right.

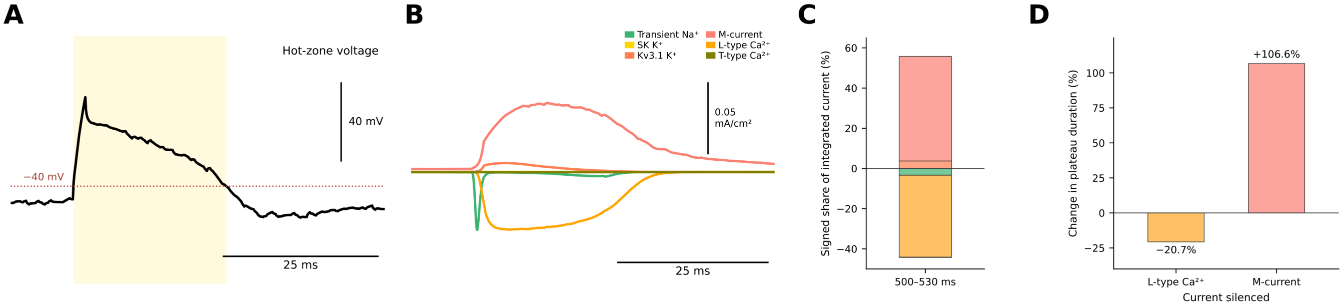


**Supplementary Figure 4. Intrinsic hot-zone currents underlying apical calcium spikes.** **(A)** Example full multicompartment L5PC hot-zone voltage trace during a canonical apical calcium spike. The shaded interval marks the detected plateau, and the dotted line indicates the plateau-detection threshold. **(B)** Mechanism-level current traces recorded at the hot-zone during the same event. The high-voltage-activated calcium current and M-current dominate the inward/outward current balance during the plateau. **(C)** Signed fractional contribution of each current from 500 to 530 ms, normalized by the sum of the absolute integrated currents. **(D)** We silenced the two largest contributors in C individually at the hot zone. Relative to the intact model, silencing the L-type calcium current shortened the plateau by 20.7%, and silencing the M-current prolonged it by 106.6%.

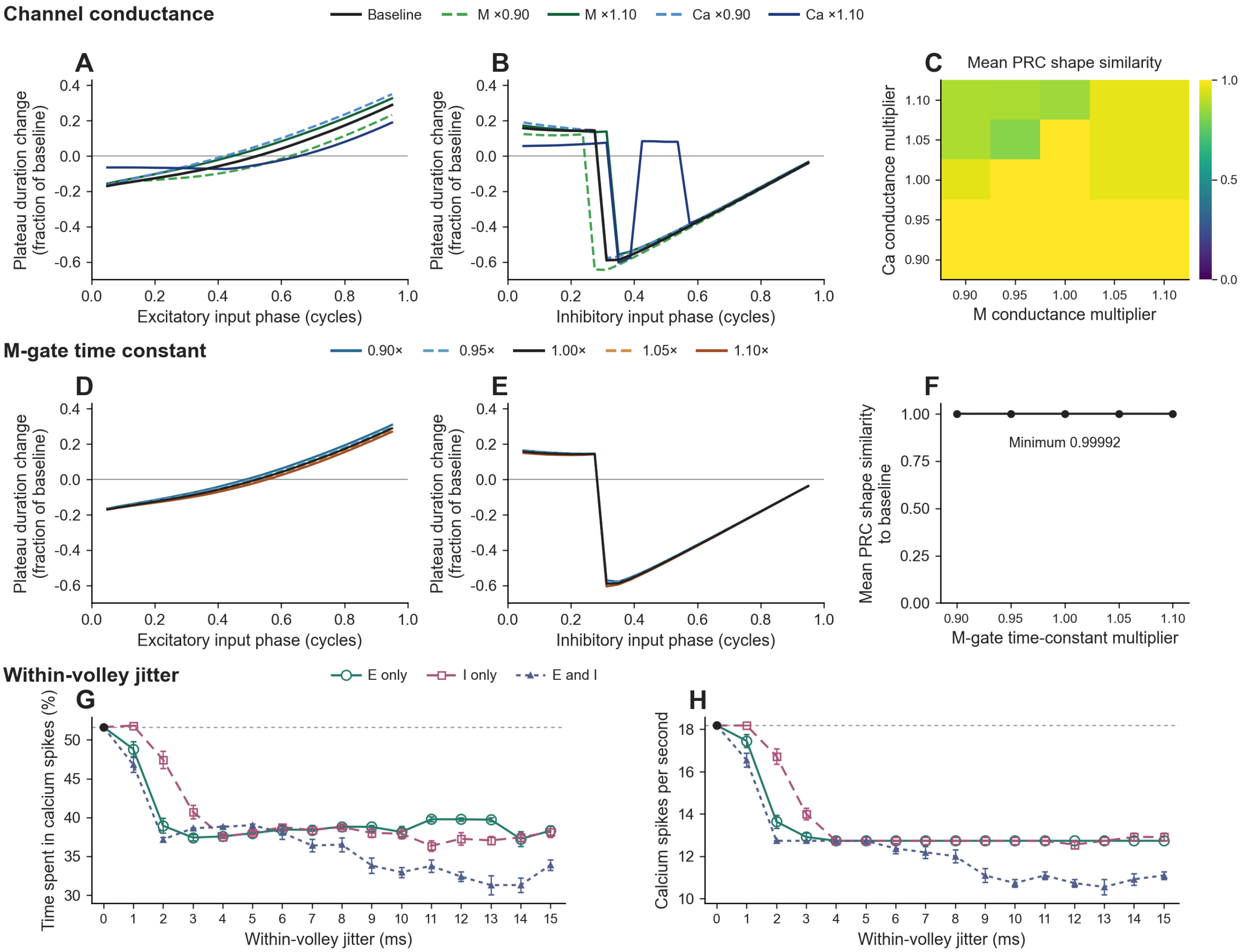


**Supplementary Figure 5. Effects of channel conductance, M-gate kinetics, and input synchrony on apical calcium spiking.** **(A, B)** Excitatory (A) and inhibitory (B) phase-response curves at baseline and after a 10% increase or decrease in calcium or M-current conductance. Positive shifts indicate plateau prolongation. **(C)** Mean similarity of the excitatory and inhibitory curves to their baseline shapes across all 25 conductance combinations. **(D, E)** Excitatory (D) and inhibitory (E) phase-response curves as the M-gate time constant varied from 0.90 to 1.10 times baseline. **(F)** Mean curve similarity to baseline, calculated as in C. **(G, H)** Time spent in calcium spikes (G) and calcium spikes per second (H) as excitatory volleys, inhibitory volleys, or both were jittered. The mean E–I lag was 4 ms. Points show means ± SEM across ten matched timing realizations at each nonzero jitter setting. Dashed horizontal lines mark the synchronous baseline.

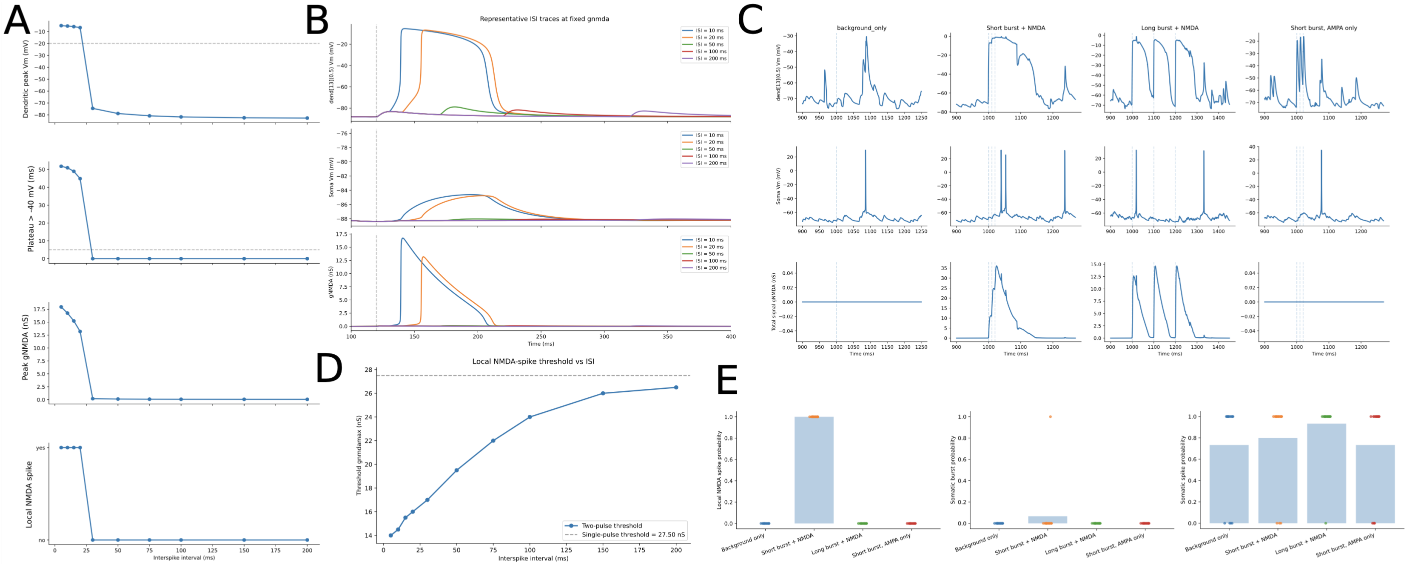



**Supplementary Figure 6. Basal NMDA-spike model calibration** (A) Isolated basal-branch paired-pulse calibration showing that short inter-pulse intervals preferentially recruit local NMDA spikes, reflected in larger dendritic depolarization, plateau duration, and NMDA conductance. (B) Representative dendritic voltage, somatic voltage, and NMDA conductance traces from the fixed-conductance ISI assay. Short intervals, especially 10–20 ms, recruited prolonged local NMDA events, whereas longer intervals failed to do so. (C) Representative structured basal-signal trials under noisy basal background, comparing background alone, short-interval AMPA/NMDA input, long-interval AMPA/NMDA input, and short-interval AMPA-only input. Dashed lines mark signal pulses or, for background alone, the nominal signal onset. (D) NMDA conductance threshold for local NMDA-spike recruitment increased with inter-pulse interval and approached the single-pulse threshold at long intervals. (E) Across repeated trials, short-interval AMPA/NMDA bursts preferentially recruited local basal NMDA spikes, supporting the use of short upstream burst patterns as the relevant signal for basal NMDA-dependent propagation.

### <u>Supplementary Methods</u>:

#### 1. Code Availability and Reproducibility

All code used to generate the main and supplementary figures will be made available on GitHub at the time of publication. The repository will include the full multicompartment L5PC model files, reduced hot-zone model code, NEURON mechanisms, simulation scripts, analysis scripts, and instructions for reproducing each figure from the provided source code. Documentation will also describe how to compile the NEURON mechanisms, run the full-cell and reduced-model simulations, and use the model for additional apical-input, basal-transfer, and recurrent-assembly analyses. Random seeds, saved intermediate outputs where appropriate, and figure-generation instructions will be provided to support full reproducibility of the reported results. Expected run times for each simulation will be provided.

#### 2. Full multicompartment L5PC model and model synapses

Full-cell simulations used the established morphologically detailed, conductance-based thick-tufted L5PC model originally developed by Hay and colleagues[1], incorporating subsequent refinements and adaptations to the same model lineage from related L5PC modeling studies[2–5]. In particular, the full multicompartment implementation used here retained the Hay morphology[1], NEURON template[1], and active-conductance framework[1], together with published updates to the biophysical/current-distribution implementation introduced in later full-cell L5PC studies[2,3]. The model contains active somatic, axonal, basal dendritic, and apical dendritic conductances and supports regenerative calcium spiking in the apical trunk hot-zone. The stimulation protocols, analysis pipelines, and figure-specific simulations described here were developed for the present study. The apical hot-zone lies near the nexus, where tuft branches converge into the primary apical trunk. For the apical motif simulations, the recruited excitatory and inhibitory contacts were placed on apical compartments with the highest density of low-voltage-activated calcium conductance. Throughout the full-cell analyses, somatic voltage was sampled from the soma, and dendritic calcium-spike activity was sampled from the apical hot-zone.

Excitatory and inhibitory inputs were implemented as conductance-based synapses, using previously published synaptic models[4–6]. Excitatory inputs used an AMPA/NMDA synapse with reversal potential 0 mV, AMPA rise and decay time constants of 0.2 ms and 1.7 ms[7], NMDA rise and decay time constants of 2 ms and 70 ms, and voltage-dependent NMDA magnesium block[6,7]. Inhibitory inputs used a GABAergic synapse with reversal potential −80 mV and rise and decay time constants of 0.2 ms and 8 ms[6]. For the naturalistic bombardment and scheduled apical motif inputs, the base synaptic conductances were 0.0004 µS for excitation and 0.001 µS for inhibition[5,6]. We used a fixed NEURON connection weight of 5.0 for each input event.

The synaptic utilization parameter was set to 1.0 for both excitatory and inhibitory contacts. Short-term depression and facilitation were disabled, as the scientific questions we pursued in this study concerned the timing and spatial organization of synaptic events rather than short-term synaptic plasticity. The same excitatory and inhibitory synapse models were used across the distributed full-cell bombardment and apical-motif simulations (i.e., for Main Figs 1, 2, 6, and 7); analysis-specific sections below describe additional event-driven basal glutamatergic mechanisms used for burst-propagation and NMDA-spike calibration assays. Exact target compartments, initial states, numerical settings, and figure-generation scripts will be provided with the released code.

#### 3. Naturalistic synaptic bombardment, event detection, and calcium spike sorting

To characterize apical calcium spikes under ongoing synaptic drive, the full L5PC model was driven with distributed stochastic excitation and inhibition to both the apical and basal dendritic trees. The input density was chosen to model the *in vivo*-like dynamics that occur during perception[8–10]. Although L5PCs contain on the order of $10^4$ anatomical synapses[5], recordings in vivo indicate that background synaptic activity can be sparse[11]. We therefore used an input pool of 100 total synaptic contacts: 40 excitatory and 10 inhibitory contacts on the apical dendritic tree, and 40 excitatory and 10 inhibitory contacts on the basal dendritic tree. This input set reflects the cortical 80/20 ratio of excitatory-to-inhibitory neurons[12,13], and presynaptic spike times were generated independently for each contact from a Poisson process with a mean rate of 5 Hz for apical contacts and 10 Hz for basal contacts, consistent with sensory-drive firing rates in cortical excitatory and inhibitory populations[14,15]. Synaptic locations and event times were sampled independently for each simulation using the conductance-based synapse models described above. The first 500 ms of each simulation were treated as an “equilibration period” and excluded from calcium-spike analysis, so that detected events reflected the ongoing driven state rather than any particular initial condition. Somatic spikes were identified from the somatic voltage trace as upward crossings of −10 mV, with a 3 ms minimum interval between detected spikes. Apical calcium events were identified from hot-zone voltage as sustained depolarizations above −45 mV lasting at least 10 ms. For each calcium event, we extracted its onset, offset, duration, peak voltage, peak time, and voltage-time area above threshold.

To relate dendritic events to somatic output, somatic spikes were counted in an event-associated window beginning 10 ms before calcium-spike onset and ending 10 ms after calcium-spike offset; the pre-onset interval was included because somatic action potentials immediately preceding hot-zone threshold crossing can backpropagate into the apical dendrite and contribute to calcium-spike initiation. If another calcium event began within the 10 ms post-event window, we ended the window at the onset of that next event. Across 3,994 calcium events, only four pairs occurred close enough together for a somatic spike to be counted with both. The resulting output measure was the number of somatic spikes associated with each detected calcium event. Each detected calcium event was then represented by a set of waveform features computed from the hot-zone voltage trace. Features were chosen to capture three intuitive aspects of each event: how long the calcium spike lasted, how large the plateau became, and how the waveform rose, persisted, and collapsed. Half-decay time, collapse slope, and post-peak shoulder prominence were computed after light Savitzky–Golay smoothing, using a 1.5 ms window and polynomial order 3. Event detection and duration measurements used the unsmoothed hot-zone voltage trace.

The event feature set included duration, peak voltage above threshold, area above threshold, mean suprathreshold voltage, peak latency as a fraction of event duration, half-decay time as a fraction of event duration, collapse slope, and post-peak shoulder prominence. Collapse slope was defined as the minimum voltage derivative in a window spanning 5 ms before to 2 ms after event offset, providing a compact measure of how abruptly the plateau terminated. Post-peak shoulder prominence quantified the largest secondary post-peak prominence after the main calcium-spike peak, normalized to the main peak above threshold; this feature entered the UMAP/GMM feature matrix and the downstream “shape” feature block used in the GLM analysis.

To capture waveform shape independently of absolute duration and amplitude, each onset-to-offset calcium-spike waveform was resampled onto 100 normalized phase bins spanning event onset to event offset. The resampled waveform was then converted to a threshold-relative, peak-normalized shape profile, $(V-V_{threshold})/\max(V-V_{threshold})$. This procedure removed absolute duration and amplitude from the waveform-PCA representation, while duration and amplitude were retained separately as explicit event features. PCA was then applied to the resulting event-by-phase-bin matrix to summarize the major modes of waveform-shape variation across events, and the first five waveform principal components were appended to the event table.

The calcium-event manifold was constructed from dendritic event features only. This allowed the waveform organization to be defined without using the output variable that was later projected back onto the manifold. The feature matrix included duration, peak voltage above threshold, mean suprathreshold voltage, peak-latency fraction, half-decay fraction, collapse slope, shoulder prominence, waveform PC1, and waveform PC2. Here, PCA served only as a compact description of normalized waveform shape: waveform PC1 and PC2 were treated as two shape features in the larger dendritic-feature vector that was subsequently standardized and passed to UMAP. Features were z-scored before embedding so that variables with different physical units and numerical ranges contributed comparably to the distance metric.

Nonlinear manifold-learning methods such as UMAP are widely used for visualization and analysis of high-dimensional biological and neural data (e.g., spike sorting), and UMAP was specifically developed as a scalable approach for visualizing local neighborhood structure in complex datasets[16,17]. Therefore, we used UMAP to visualize local relationships among calcium-spike waveforms in a two-dimensional space. In this context, nearby points correspond to calcium events with similar standardized duration, amplitude, and shape features; broader separations were interpreted qualitatively rather than as calibrated metric distances. UMAP was run with 20 neighbors, minimum distance 0.15, Euclidean distance, and random state 0. The 20-neighbor parameter set the approximate size of the local neighborhood preserved by the embedding, and the minimum-distance parameter controlled how tightly nearby events could be packed in the two-dimensional visualization.

Gaussian mixture models (GMMs) provide a standard model-based clustering framework for partitioning continuous feature spaces into probabilistic components, making them useful for data-driven subclassification when events vary along multiple correlated feature axes[18–20]. For subclass definition, GMMs with full covariance were fit to the same standardized dendritic-feature space used for embedding, rather than to somatic output. Models containing 1–6 candidate components were tested, with 10 initializations per component count. Model order was selected using the Bayesian information criterion (BIC), a likelihood-based model-selection criterion that penalizes additional model parameters and is commonly used to compare mixture models with different numbers of components[18–20]. The six-component model had the lowest BIC, providing a compact data-driven partition of the event-feature space. These subclasses were used to organize representative calcium-spike waveforms and to visualize event diversity, not to impose a priori physiological categories. After the dendritic-event manifold was constructed, the same embedded events were recolored by their associated somatic spike counts. Of the 3,994 calcium events detected across 500 simulations, 3,981 had complete data for the nine features and were used for both the embedding and the duration-output analyses. Calcium-spike duration was divided into 12 quantile bins. For each bin, we computed the mean somatic spike count and the probability of producing 0, 1, 2, or ≥3 somatic spikes. The approximately 25 ms duration criterion used later in the study was chosen from this duration-output relationship as an operational threshold for calcium spikes that entered the burst-producing, ≥2-spike output regime.

#### 4. Cross-validated Poisson GLM feature-block analysis

Feature-to-response predictive models are widely used in neuroscience to quantify how candidate covariates relate to neural activity, with held-out or cross-validated performance helping to distinguish reproducible structure from overfitting[21,22]. Accordingly, we used a cross-validated Poisson GLM feature-block analysis to quantify which dendritic calcium-spike features were most informative about associated somatic output. The response variable was the number of somatic spikes assigned to each calcium event using the event-associated output window described above. Analyses used the same 3,981 calcium events from 499 simulation seeds used for the calcium-event manifold. Features were grouped into three physiologically interpretable blocks. The duration block contained calcium-spike duration. The amplitude block contained peak voltage above threshold and mean suprathreshold voltage. The shape block contained peak-latency fraction, half-decay fraction, collapse slope, shoulder prominence, waveform PC1, and waveform PC2. This grouping allowed us to ask whether somatic output was best predicted by how long the calcium spike lasted, how strongly it depolarized the hot-zone, or by more detailed waveform-shape features.

Poisson generalized linear models provide a standard regression framework for non-negative count-valued responses, and GLM-based approaches are widely used in neuroscience to relate neural spiking to stimulus, history, ensemble, or other covariates[23,24]. Because the output variable was a spike count, we modeled somatic output with Poisson generalized linear models. Before fitting each model, predictor features were standardized using the mean and standard deviation of each predictor in the training fold. The same values were used to standardize the held-out events. A very small L2 regularization penalty ($\alpha = 10^{-6}$) was included for numerical stability, but was not intended to impose strong feature selection. The null model predicted only the mean somatic spike count in the training data. Model performance was quantified on held-out events using Poisson deviance explained relative to this null prediction:

$$\text{deviance explained} = 1 - \frac{D_{\text{model}}}{D_{\text{null}}}.$$

Here, $D_{\text{model}}$ is the Poisson deviance of the fitted model on held-out events, and $D_{\text{null}}$ is the deviance of the training-mean null model evaluated on the same held-out events. This metric is analogous to an out-of-sample $R^2$ for count data: values near zero indicate performance similar to the null model, whereas larger positive values indicate that dendritic event features predict somatic spike count better than the mean response alone.

Cross-validation was used to estimate out-of-sample predictive performance by fitting each model on a subset of calcium events and evaluating it on held-out events not used for fitting. To make performance comparisons fair across feature blocks and ablation models, all models were evaluated using the same train/test splits. We used five-fold seed-grouped cross-validation, in which all calcium events from a given simulation seed were assigned to the same fold, preventing events from the same stochastic simulation from appearing in both the training and held-out sets. This reduced leakage from shared stochastic input histories within a simulation.

Models were evaluated in two complementary ways. First, isolated feature-block models were fit using duration-only, amplitude-only, or shape-only predictors. These models asked how much predictive power each feature class carried on its own. Second, ablation models were fit by removing one feature block from the full model. The full model contained duration, amplitude, and shape features; the ablation models were full-minus-duration, full-minus-amplitude, and full-minus-shape. These models asked how much predictive performance was lost when each feature class was removed while the others remained available. To calculate overall performance, we summed the held-out model deviance across all five folds, did the same for the null deviance, and applied the equation above to those totals. For ablation analyses, feature-block importance was summarized as the decrease in deviance explained relative to the full model. Thus, a large ablation loss indicated that the removed feature block carried unique predictive information about somatic output beyond the other calcium-spike features. Error bars show the SEM across the five folds for deviance explained in Fig. S2C and for the within-fold loss in deviance explained in Fig. S2D.

To test whether removing duration reduced predictive performance more than removing amplitude or shape (Fig. S2D), we drew 4,999 bootstrap samples of the 499 simulation seeds with replacement, retaining all calcium events from each sampled seed. In each resample, we refit the models using the same five seed-grouped folds for all models and calculated the two paired differences in ablation loss. We centered each bootstrap distribution by subtracting the observed difference, calculated a two-sided p-value for each comparison, and applied the Holm correction across the two comparisons.

#### 5. Hot-zone input motif sweep

The recurring motif sweep was designed to test which hot-zone excitation–inhibition timing patterns most effectively sustain functionally relevant calcium spiking in the full L5PC model. The analysis was motivated by the ongoing-bombardment simulations described previously in Section 3, in which stochastic apical input naturally contained many E/I inter-event intervals but those intervals were not explicitly specified *a priori*. We therefore kept the same conductance-based synapse mechanisms and the same ongoing basal operating regime, but recruited a subset of the existing apical contacts to deliver a repeating excitation–inhibition sequence at the hot-zone.

For the Fig. 2 sweep, basal dendrites received the same ongoing stochastic bombardment described previously in Section 3: 40 excitatory and 10 inhibitory basal contacts, each driven at 10 Hz. Of the 40 excitatory and 10 inhibitory apical contacts, 9 excitatory and 9 inhibitory contacts delivered the scheduled motif. During the stimulation period, scheduled volleys replaced the stochastic inputs at these contacts. The remaining 31 excitatory and 1 inhibitory apical contacts continued to receive independent Poisson input at 5 Hz per contact. Each scheduled motif was parameterized by two timing variables. Excitatory volley frequency was set by the interval $T$ between successive excitatory volleys ($f = 1000/T$, with $T$ in ms and $f$ in Hz). The inhibitory lag $\phi$ defined the delay between each scheduled excitatory volley and the corresponding inhibitory volley. In each cycle, the scheduled excitatory contact group was activated at time $t$, and the scheduled inhibitory contact group was activated at $t + \phi$. The sweep tested recurrence intervals from 16 to 100 ms in 2 ms steps (43 frequencies spanning 10–62.5 Hz) and inhibitory lags from 1 to 15 ms in 1 ms steps. All tested lags were shorter than the excitatory recurrence interval. Synaptic strengths and kinetics were held fixed across timing conditions as described in Section 2.

For each simulation seed, the scheduled contacts were distributed across 10 compartments sampled from the 29 apical compartments with the highest density of low-voltage-activated calcium conductance. Stochastic apical and basal background contacts were sampled from their respective dendritic trees, as in Section 3. We tested all 645 frequency–lag combinations with the same 100 seeds, holding contact locations and background event times fixed across conditions within each seed. The first 500 ms of each simulation were treated as an equilibration period. Motif stimulation then ran from 500 to 1,500 ms. We detected plateaus from the hot-zone voltage trace at the distal end of apical section 51. Suprathreshold periods at or above −40 mV were joined across dips of up to 1 ms, and events lasting at least 25 ms were retained. Plateau occupancy was the percentage of the one-second stimulation period occupied by these events, counting only the portion of each plateau within that window. Plateau rate was the number of qualifying plateaus whose onsets fell within the window, expressed per second.

Figure 2B shows mean plateau occupancy across the 100 seeds at each excitatory volley frequency and inhibitory lag. For Fig. 2C, we first averaged plateau rate across seeds at each frequency–lag combination, then plotted the highest mean rate across lags at each frequency. For Fig. 2D, we held excitation at the frequency with the highest mean plateau rate and plotted the rate across all inhibitory lags. The corresponding excitatory recurrence interval was 24 ms (41.67 Hz, reported as 42 Hz in the main text and figure). Figure 2E shows input rasters and hot-zone voltage from the same seed (seed 4) and the same 300 ms window (180–480 ms after motif onset) for 42 and 25 Hz excitation, each at 3 and 10 ms inhibitory lag.

To test how the preferred timing depended on volley size (Fig. S3), we varied the number of apical excitatory and inhibitory contacts recruited into each volley while holding per-contact synaptic strength fixed. We tested all 645 frequency–lag combinations for each of 63 recruitment settings using the same five background seeds (0–4). We averaged plateau rate across seeds at each frequency and lag before identifying the best lag at each frequency (Fig. S3A) and the peak across all frequencies and lags for each recruitment setting (Fig. S3B). We retained all frequency–lag pairs tied for the highest mean rate. The 100-seed comparison for nine excitatory and nine inhibitory contacts includes these five seeds.

#### 6. Reduced hot-zone model and PING-timed input analyses

To interpret the timing effects observed in the full multicompartment model, we used a previously published two-variable reduced nexus model of Dudai et al[4]. This reduced model was developed rigorously from the same L5PC modeling lineage and was designed to capture the plateau and termination phases of apical calcium spikes[4]. Briefly, the model represents the apical hot-zone as a single effective compartment whose dynamic variables are membrane voltage and the activation gate of the M-current. The L-type calcium current activation is treated as an instantaneous function of voltage, and its inactivation is held fixed. The resulting model isolates the interaction between inward calcium current and outward M-current, the current pair most directly responsible for calcium-spike maintenance and collapse. We provide additional evidence for this model reduction in supplementary figure 4, showing quantitatively that the L-type calcium current and M-currents dominate the hot-zone during a calcium spike (see Supplementary Fig 4B-D and related methods below in Section 13).

We used this reduced model as a dynamical-systems assay for PING-like input timing. Reduced-model inputs were implemented as brief synaptic-like current waveforms rather than conductance-based synapses, as done previously in Dudai et al.[4] This allowed us to ask how precisely timed $PING_E$-like and $PING_I$-like inputs interact with the model’s intrinsic calcium/M-current trajectory, independent of the full morphology and synaptic placement. The first $PING_E$ input initiated a calcium-spike-like plateau. Additional $PING_E$-like or $PING_I$-like inputs were then delivered at defined times during or after the plateau. Reduced-model input amplitudes were specified on the effective current scale of the Dudai et al. nexus reduction[4], rather than converted directly from the conductance-based synapses used in the full multicompartment model. Unless otherwise stated, each E-like and I-like input represented an aggregate network-level volley. We used the waveform time constants from the Fig. 9 simulations of Dudai et al.[4] All inputs had a 0.5 ms rise time constant. The decay time constant was 8 ms for the initiating excitation and 5 ms for the added excitatory and inhibitory inputs. To compare timing effects at matched strength, we set the baseline scaling coefficients of the added inputs to +0.001 μA for excitation and −0.001 μA for inhibition. This matched-strength baseline was not assumed to be uniquely required: E-like and I-like input strengths were varied *explicitly* in the phase-response analyses, and calcium- and M-current conductances were varied in the robustness analyses as well. Simulations were integrated in Python and sampled on a 0.025 ms grid. In the synchrony analyses below, the same aggregate volleys were further decomposed into equal-amplitude quanta to model temporally dispersed, more unitary-like components while preserving total E-like and I-like drive.

Two PING-relevant input timings were analyzed explicitly. $PING_I$ refers to an early inhibitory input delivered shortly after a $PING_E$-like input, corresponding to the short E→I lag identified in the full-model motif sweep. We also use $PING_E$ to refer to the next excitatory input in the recurring sequence, which arrives later in the same calcium-spike trajectory, near the time when the plateau would otherwise begin to collapse. In the example traces, inhibition followed the initiating excitatory input by 3 ms (Fig. 3B), or a second excitation followed it by 25 ms (Fig. 3C). For comparison, we also tested non-PING timings, including inhibition or excitation at 10 ms (Fig. 3D,E) and excitation at 30 ms, after plateau collapse (Fig. 3F). For each condition, we compared the voltage trajectory, M-current activation, and reconstructed calcium-current activation to the no-additional-input trajectory. Plateau duration in these example traces was measured from the first upward crossing of −45 mV to the first subsequent downward crossing.

Phase-response analyses were used to generalize these representative examples. First, a reference calcium spike was initiated with the E-like input alone. For the phase-response curves (Fig. 3G,H), the first upward crossing of −30 mV defined calcium-spike onset, and the last downward crossing of −30 mV defined collapse. The interval between these crossings in the reference trace defined the calcium-spike cycle ($T_{cycle}$). E-like or I-like inputs were then delivered at 30 evenly spaced phases spanning 5% to 95% of this cycle. For each input phase, we measured how much the added input shifted the calcium-spike collapse time relative to the reference trajectory:

$$\Delta\phi = \frac{t_{collapse,\ input} - t_{collapse,\ reference}}{T_{cycle}}.$$

Positive values indicate calcium-spike prolongation, whereas negative values indicate earlier collapse. Each phase was tested at 0.5, 1, and 2 times the baseline input strength. These phase-response curves were used to identify when inhibition or excitation was constructive for sustaining the calcium spike, and to relate those windows to the $PING_I$ and $PING_E$ components of the recurring motif.

#### 7. Refractory-period and synchrony analyses in the reduced model

The same reduced hot-zone model was used to ask how PING-like timing affects repeated calcium-spike generation. The single-spike phase-response analyses identified when $PING_E$ and $PING_I$ inputs prolong or shorten an ongoing plateau. The refractory-period and synchrony analyses asked a complementary question: whether PING timing also helps the hot-zone recover more quickly to support a denser packing of repeated calcium spikes across successive cycles.

For the refractory-period assay, we compared two PING fragments that differed only in whether the final inhibitory component was present. Timing was defined relative to an initiating $PING_E$ input rather than by absolute simulation time. The shorter fragment sequence was $PING_E \rightarrow PING_I \rightarrow PING_E$: an initiating excitatory input, an inhibitory input after the short PING inhibitory lag, and the next excitatory input one recurrence interval later. The full sequence was $PING_E \rightarrow PING_I \rightarrow PING_E \rightarrow PING_I$, which added the I-like input that would normally follow that next excitatory input in a recurring PING cycle. In the representative protocol, the PING inhibitory lag was 2 ms and the recurrence interval was 25 ms. Therefore, the assay isolated the effect of the final $PING_I$ input on calcium-spike termination and recovery, while keeping the preceding sequence identical.

Re-excitability was quantified by delivering an additional test E-like input after the first calcium spike ended. The first calcium spike was detected as the first voltage excursion crossing −30 mV from below, and its end was defined as the first subsequent return below −30 mV. Test excitatory inputs were then delivered at delays from 0 to 30 ms after this offset in 1 ms steps. At each delay, test-input amplitude was swept from 0 to 0.0025 μA in 0.00005 μA steps. A second calcium spike was scored when voltage crossed 0 mV from below after the test input began. The re-excitation threshold was defined as the smallest test-input amplitude that produced this second spike. Figure 4C expresses this strength relative to the initiating input and shows test-input timing relative to that same initiating input. A test input matching the initiating input could again evoke a spike when M-current activation had fallen to approximately 0.18. We therefore used 0.18 as a common recovery level for both sequences (Fig. 4A,B). In the upper comparison in Fig. 4B, we measured when each sequence reached this level, starting both measurements at the time of peak M-current activation in the full sequence. In the lower comparison, we measured recovery from each sequence’s own peak.

To test the role of synchrony, repeated PING-like input sequences were delivered while progressively degrading the temporal precision of each $PING_E$ and $PING_I$ volley. The initiating excitatory input was fixed. Subsequent volleys followed a 25 ms recurrence interval with a nominal E–I lag of 4 ms. Each subsequent volley was divided into five equal-amplitude quanta. When jitter was zero, all five quanta occurred at exactly the same time. When jitter was nonzero, each quantum was delayed independently by an offset drawn from the absolute value of a zero-mean normal distribution. This preserved the total E and I drive strengths in each volley while spreading the inputs over time. Jitter levels of 0, 1, 5, and 10 ms were tested, where each level specified the standard deviation of the normal distribution before taking the absolute value. For Fig. 5E–H, we analyzed ten 550 ms recordings per level. The zero-jitter recordings were identical.

Four summary measures were extracted from the synchrony simulations. Calcium-spike onset was identified by an upward crossing of 0 mV and offset by the first subsequent return to −30 mV or below. First, for each recording, we measured the time from peak M-current activation during the first calcium spike to its lowest value before the next spike began (Fig. 5E). We used two-sided one-sample *t*-tests for comparisons with the fixed zero-jitter baseline and Welch’s *t*-tests between nonzero jitter levels, with Holm correction across all six comparisons. Second, we measured the fraction of all recurring excitatory quanta that arrived between calcium-spike offset and the M-current gate’s return to 0.18 or below (Fig. 5F). Third, we calculated the percentage of the 550 ms recording spent in calcium spikes by summing the durations of completed spikes and dividing by recording duration (Fig. 5G). Fourth, calcium-spike frequency was computed as the number of spike onsets per second (Fig. 5H). Together, these analyses tested whether synchronous PING-like timing supports repeated calcium-spike production by concentrating inhibition and excitation into the phases of the hot-zone calcium spike trajectory where they are most effective.

To distinguish the effects of excitatory and inhibitory synchrony, we jittered excitatory volleys alone, inhibitory volleys alone, or both, from 0 to 15 ms in 1 ms steps (Fig. S5G–H). For each jittered volley, we subtracted the mean offset of its five quanta so that their mean arrival time remained at the scheduled volley time. This preserved the 4 ms mean E–I lag in every cycle. At each nonzero jitter level, we used ten matched timing realizations across the three conditions. All three shared the same synchronous baseline. We measured the percentage of recording time spent in calcium spikes and the number of calcium spikes per second as in Fig. 5G,H.

#### 8. Basal-event transfer analyses

Basal-event transfer analyses were performed in the full multicompartment L5PC model to test whether PING-timed apical input changed how basal excitatory events were converted into somatic depolarization. These simulations used the same conductance-based synapse models described above and the split-input architecture described in Section 5. For Fig. 6B–E, we analyzed 1,000 pairs of recordings. Within each pair, synaptic locations and strengths, basal input patterns, and stochastic apical background input were identical. Nine excitatory and nine inhibitory apical contacts delivered the scheduled motif. Excitatory volleys recurred every 26 ms (38.46 Hz), with the inhibitory volley centered 3 ms later in both conditions (Fig. 6A). Under synchronous PING, all nine contacts of each volley were activated together. Under jittered PING, we drew one independent half-normal offset per contact (10 ms scale) and subtracted the mean of the nine offsets separately for each excitatory and inhibitory volley. This spread the arrivals within each volley while preserving its center, its input count, and the 3 ms separation between volley centers in every cycle.

We identified apical calcium plateaus lasting at least 25 ms that began during the one-second stimulation period. For each recording, we calculated the percentage of all basal excitatory arrivals during that second that fell within the first 25 ms after a plateau began (Fig. 6B). Plateau onset was determined separately in each recording, so a given basal input could arrive during a plateau under synchronous PING, under jittered PING, or under both conditions.

For basal inputs arriving in these windows, the primary subthreshold transfer metric was the peak baseline-subtracted somatic depolarization in the 0–10 ms post-event window. The baseline was the mean somatic voltage from 8 to 1 ms before the arrival. If a somatic spike occurred within 10 ms after the arrival in either recording, we excluded that arrival from the voltage analysis in both. Within each recording, we totaled the remaining peak voltage changes, retaining their signs, and expressed the result in mV per 100 basal excitatory arrivals over the full stimulation second (Fig. 6C).

We also measured the somatic response once per apical plateau (Fig. 6D). For each plateau, we subtracted the mean somatic voltage in the 2 ms before onset from the highest somatic voltage reached between onset and offset. We omitted voltage samples from 2 ms before to 5 ms after each somatic spike. If no samples remained for either the baseline or the peak, the plateau contributed only to the plateau count. We reported the total somatic peak rise per second and the number of plateaus per second (inset). For Fig. 6B–D, we compared recordings within seed pairs using two-sided paired $t$ tests with Holm correction across the three panels.

To test how the somatic response depended on recent basal activity, we measured the interval from each basal excitatory arrival to the preceding excitatory arrival anywhere on the basal tree. With 40 independent 10 Hz Poisson spike trains providing basal excitation, the median gap between arrivals across the tree was only 1.73 ms. We pooled the observed gaps across the 1,000 seeds, ranked them by duration, and labeled the three equal-sized groups short, intermediate, and long. This placed the group boundaries at 1.02 and 2.74 ms. Thus, “long” denotes a gap in the longest third for this input population. Among the 6,209 distinct long-gap arrivals that contributed to Fig. 6E in either condition, the median gap was 5.7 ms and the longest was 27.4 ms. To prevent overlap between the voltage measurement windows of sampled inputs, we retained the first arrival in the stimulation period and then the next arrival more than 18 ms after each retained arrival. This selection was identical for synchronous and jittered PING. Each sampled input kept its gap classification from the full input train, including when the preceding arrival fell outside the plateau window.

For each gap group, we applied the plateau-window and spike-exclusion criteria from Fig. 6C and calculated the difference in total somatic peak rise (synchronous minus jittered PING) over time within each seed pair. At each time point, we expressed the mean paired difference for that group as a percentage of the full-second difference across all three sampled groups (Fig. 6E). Shading shows pointwise 95% confidence intervals from 10,000 bootstrap resamples of whole seed pairs. Solid segments mark times when a group’s paired difference excluded zero using a 95% confidence band simultaneous across groups and time points, calculated from 50,000 resamples of seed pairs.

#### 9. Mutual information and transfer entropy between basal input and somatic voltage

Mutual information provides an information-theoretic measure of statistical dependence between variables and is widely used in neuroscience to quantify how much observing a neural response reduces uncertainty about the stimulus, behavioral variable, or experimental condition that generated it[25,26]. Here, we asked how much the somatic voltage response revealed about whether a basal excitatory input had arrived, and whether that information differed between synchronous and jittered PING. For both analyses, we divided the one-second stimulation period into 2 ms bins. In each recording, we retained bins that fell entirely within the first 25 ms after an apical calcium plateau began. A bin was classified as occupied if at least one excitatory input arrived at any basal contact and as empty otherwise. We excluded a bin from both recordings in a pair if a somatic spike occurred in either recording within 10 ms after the bin ended.

For Fig. 6F, we measured the highest somatic voltage in the 20 ms after each bin ended and subtracted the mean voltage measured 8 to 1 ms before the end of that bin. Spikes occurring more than 10 ms after bin end could contribute to this peak. We classified peak rises as low, intermediate, or high using common cutoffs of 1.33 and 8.05 mV, fixed from the original 100-pair calibration by pooling peak rises across the two reference conditions over the full stimulation second.

Across 1,000 matched recording pairs, 68,626 bins qualified under synchronous PING and 15,473 under jittered PING. Synchronous PING generated more apical plateaus, and a larger fraction of bins in its plateau windows passed the paired spike exclusion (62% versus 48%). Because the spike exclusion is paired, the jittered partner can affect which bins qualify even in a synchronous recording. In both conditions, we estimated the information per eligible bin about whether a basal input had arrived. Within each condition, we pooled the occupied and empty bins across recordings and calculated mutual information between input presence and peak-rise category. We corrected for finite-sample bias by subtracting the information expected under independence given the observed input and response category counts. We obtained 95% confidence intervals by leaving out one seed pair at a time and tested the difference between conditions by randomly swapping condition labels within pairs 9,999 times (two-sided test). The paired jackknife 95% confidence interval for the difference (synchronous minus jittered PING) was 0.00254 to 0.00482 bits per eligible bin.

For Fig. 6G, we used transfer entropy[27] to ask how much knowing whether a basal input had arrived improved prediction of somatic voltage at each delay from 1 to 10 ms after the bin ended. We accounted for the somatic voltage at bin end, whether it had risen over the preceding 2 ms, and the bin’s position in the 26 ms apical motif cycle. We divided the cycle into thirteen 2 ms phases. We classified both the voltage at bin end and the voltage at each subsequent delay using the same three levels, with cutoffs of −68.26 and −63.69 mV fixed from eligible bin-end voltages in the original 1,000-pair calibration. For each combination of voltage level, rising or nonrising voltage, and cycle phase, we calculated bias-corrected mutual information between input presence and voltage at the specified delay. We then averaged across these combinations in proportion to their frequency within each condition, yielding transfer entropy in bits per eligible bin.

The same difference in available plateau time and spike exclusions yielded 554,859 eligible bins under synchronous PING and 126,487 under jittered PING across 8,000 matched recording pairs. The smaller number of eligible bins under jittered PING contributed to its wider confidence band. Within each condition, the same bins contributed at every delay, and we estimated uncertainty across whole recording pairs. Shading shows pointwise 95% confidence intervals estimated by leaving out one seed pair at a time. To identify individual delays with a difference between conditions, we used a paired Gaussian multiplier bootstrap with 50,000 draws. Each draw retained the largest absolute standardized difference across the ten delays, providing a two-sided test at each delay with familywise error controlled at 0.05.

#### 10. Basal NMDA-spike and burst-propagation simulations

Two-cell burst-propagation simulations were used to test whether apical PING-induced bursting in one L5PC could recruit nonlinear basal dendritic events in a downstream L5PC. We recorded somatic spike trains from the upstream full multicompartment L5PC and replayed each train into a separately simulated downstream full multicompartment L5PC. The upstream cell received the basal and apical background input described in Section 8. Across 100 matched pairs, the scheduled apical motif comprised nine excitatory and nine inhibitory contacts driven for 5 s at 38.46 Hz. Within each pair, synaptic locations, background spike trains, and the centers of the excitatory and inhibitory volleys were identical. We compared synchronous PING with 10 ms jitter in both volleys, preserving the 3 ms mean E–I lag as described in Section 8. The downstream cell received basal background input from 40 excitatory and 10 inhibitory sources, each firing independently at 10 Hz and contacting 12 basal sites. A constant 0.20 nA depolarizing current was applied at the soma. Downstream background spike trains and synaptic locations were matched within each pair.

Upstream somatic spikes were transmitted to the downstream cell through event-driven basal AMPA/NMDA synapses based on Polsky et al.[28]. This synaptic model contains fast AMPA and slower voltage-dependent NMDA components, allowing closely spaced presynaptic spikes to accumulate NMDA receptor activation and recruit a local regenerative event[28]. In simulations by Polsky et al.[28], eight presynaptic neurons each made 12 synaptic contacts onto the same three basal branches of a downstream L5PC. With 96 contacts concentrated on those branches, presynaptic bursts could recruit basal dendritic NMDA spikes. We adopted this principle of concentrating feedforward excitation on selected basal branches in our two-cell simulations, where each upstream somatic spike activated ten contacts on each of 12 downstream basal branches (120 contacts total). Transmission was triggered when the upstream somatic voltage crossed 0 mV on the rising phase of each spike. The nominal feedforward delay was 2 ms, with a Gaussian timing offset drawn once per contact (SD 0.5 ms) and held fixed within each pair. Short-term depression was disabled.

To choose feedforward synaptic strengths for Fig. 7C, we tested whether a single upstream spike or a pair of spikes separated by 9 ms triggered a downstream basal NMDA spike. We tested 15 combinations of AMPA and NMDA conductance using the same 50 background input patterns. At the strengths used in Fig. 7C (1.5 nS AMPA and 3.125 nS NMDA per contact, with a NetCon weight of 1.0), a single spike triggered a downstream NMDA spike in 0 of 50 trials, whereas a pair triggered one in 49 of 50 trials.

Somatic spikes in the upstream L5PC were detected at upward crossings of −10 mV, with a 3 ms minimum interval between detected spikes. Upstream somatic bursts were then defined as groups of at least two spikes with successive interspike intervals no greater than 20 ms. This definition reflects the preferential recruitment of basal NMDA spikes by closely spaced presynaptic inputs[28], also evident in our local basal-branch assay (Fig. S6E). Each upstream burst was counted once, at its first spike (Fig. 7B). For both the feedforward calibration and Fig. 7C, we counted one downstream basal NMDA spike each time the summed NMDA conductance across the 120 feedforward contacts exceeded 400 nS for at least 5 ms. For Fig. 7B–C, we counted events whose onsets fell between 1 and 2 s after motif onset and compared rates across 100 matched pairs of synchronous and jittered PING recordings using two-sided paired $t$ tests.

#### 11. Assembly simulations and selectivity index

Assembly simulations tested whether the same apical timing mechanism could bias recurrent burst propagation in favor of the assembly receiving synchronous PING. Each simulation contained two assemblies, labeled A and B, with five full multicompartment L5PCs per assembly. We simulated 100 matched networks. Within each network, the five cells of assembly A received independent background input patterns, and each cell in assembly B received the same pattern as its counterpart in A. Each cell received 40 excitatory and 10 inhibitory basal contacts driven at 10 Hz. During motif stimulation, 31 excitatory and one inhibitory apical contact continued to receive stochastic input at 5 Hz. The remaining nine excitatory and nine inhibitory apical contacts delivered the scheduled motif at 38.46 Hz. In the assembly-A-targeted condition, assembly A received synchronous PING and assembly B received jittered PING. In the assembly-B-targeted condition, the assignment was reversed. Jitter was applied to both excitatory and inhibitory volleys as in Section 8. Volley centers and the 3 ms mean E–I lag were matched across assignments. External background inputs and recurrent connections were held fixed across the swap. Connectivity was all-to-all within an assembly, excluding self-connections, with no connections between assemblies. Each somatic spike activated 120 basal AMPA/NMDA contacts across the other four cells in the same assembly, using the per-contact strengths and delay distribution described in Section 10 (Fig. 7D).

Cell-level somatic bursts were detected as groups of at least two spikes with successive interspike intervals no greater than 20 ms. Within each assembly, the first unassigned burst onset opened a 50 ms window. We counted one full-assembly burst if all five cells began a burst within that window. Each cell counted once, and the first burst onset after the window closed started the next window. Fig. 7E shows the mean rate ± SEM across the 100 networks for each assembly under both assignments of synchronous PING.

For each network and apical assignment, the selectivity index was

$$SI = \frac{R_A - R_B}{R_A + R_B},$$

where $R_A$ and $R_B$ are the full-assembly burst rates of assemblies A and B. The combined rate was nonzero in all 200 runs. Positive values therefore indicate selectivity favoring assembly A, whereas negative values indicate selectivity favoring assembly B. In Fig. 7F, each line connects the two selectivity values obtained from the same network when the synchronous PING assignment was reversed.

#### 12. Calcium-spike traveling wave and somatic gain assays

Controlled full-model assays were used to verify the canonical behavior of apical calcium spikes in our implementation of the L5PC model. These assays were intentionally simpler than the ongoing-bombardment and scheduled-motif simulations described above. A calcium spike was evoked with a brief square-pulse current injection (0.5 nA, 2 ms) to the apical hot-zone, and the resulting voltage response was sampled along the apical trunk path linking the hot-zone to the soma.

The hot-zone-to-soma path was defined directly from the model morphology by following parent-child section relationships from the hot-zone region back toward the soma. Voltage and available ionic current variables were then sampled along this ordered apical-trunk path during a representative hot-zone-initiated calcium spike. For all compartments, time zero was set to the voltage peak at the hot-zone (Fig. S1C–E). This analysis was descriptive: it was used to visualize the inward movement of the depolarizing waveform and the accompanying current signatures, not to fit a formal wave-speed model.

Somatic gain was quantified with a current-probe assay (Fig. S1F). We varied the amplitude of a 2 ms somatic current pulse from 0 to 1 nA in 50 evenly spaced steps, both with and without the apical pulse. The somatic probe began 15 ms after the scheduled apical pulse onset. At each amplitude, we used the same 100 realizations of apical and somatic background current noise in both conditions and recorded whether the soma spiked during the probe or in the following 15 ms. The baseline $I_{50}$ was defined as the somatic probe amplitude that produced spiking on 50% of no-calcium-spike trials. Probe amplitude was plotted as the percentage change from this baseline, so 0% on the horizontal axis denotes the baseline $I_{50}$.

A separate basal-timing assay (Fig. S1H) tested how this gain effect depended on the timing of basal input relative to the apical pulse. A 0.5 nA, 2 ms current pulse was delivered to a basal dendrite at 90 evenly spaced times ranging from 30 ms before to 60 ms after apical pulse onset. At each timing, the protocol paired trials with and without the apical pulse using the same 100 background noise realizations. We counted somatic spikes during the basal probe and in the following 20 ms. For each pair, we subtracted the spike count without the apical pulse from the count with it. Positive differences contributed their observed number of extra spikes, and pairs with equal or fewer spikes contributed zero. The shading in Fig. S1H shows the mean number of extra spikes at each probe time.

#### 13. Hot-zone current decomposition and conductance silencing

Hot-zone current-decomposition analyses were performed in the full multicompartment model to identify which local conductances were most strongly engaged during a canonical apical calcium spike. Because these validation assays were designed to isolate calcium-spike propagation and current contributions rather than responses to distributed synaptic bombardment, ongoing synaptic inputs were omitted. Instead, fixed piecewise-constant Gaussian current backgrounds were used to place the cell in a reproducible, non-static operating regime: the hot-zone stimulation target received a current background with mean 0.15 nA and SD 0.02 nA, and the soma received a separate current background with mean 0.35 nA and SD 0.02 nA. Both noise waveforms were updated every 0.5 ms and generated from fixed random seeds, so the identical background waveforms were reused across the control current-decomposition run and each conductance-silencing comparison.

During a representative calcium spike, voltage and mechanism-level currents were sampled at the stimulated hot-zone site (Fig. S4A,B). We analyzed six currents: transient sodium, L-type calcium, T-type calcium, SKv3.1 potassium, SK-E2 potassium, and M-current. For each mechanism, the current trace was integrated over the first 30 ms after pulse onset (500–530 ms) while preserving its sign. Each signed integral was then divided by the sum of the absolute integrated currents across all six mechanisms, $\int I_k(t)\,dt / \sum_j |\int I_j(t)\,dt|$. This normalization prevented inward and outward currents from canceling in the denominator and expressed each mechanism as a signed fractional contribution among the six currents analyzed (Fig. S4C).

Conductance-silencing analyses were then used as a local sensitivity assay. For each tested current class, the corresponding maximal conductance was set to zero throughout the stimulated apical section, the same controlled calcium-spike assay was rerun, and plateau duration was remeasured using the same detection rule. Plateaus were detected at or above −40 mV for at least 5 ms, allowing gaps of up to 1 ms below threshold. Conductance values were restored before testing the next current class. The effect of each manipulation was reported as the percent change in plateau duration relative to the matched control simulation. Fig. S4D shows the effects of individually silencing the two largest contributors in Fig. S4C, the L-type calcium current and the M-current.

#### 14. Robustness of phase-response structure to changes in channel conductance and M-gate kinetics

We performed robustness analyses to test whether the reduced-model phase-response structure depended on a single finely tuned intrinsic parameter set. The same reduced hot-zone model and phase-response procedure described in Section 6 were used, with separate sweeps of maximal calcium and M-current conductances and of the M-gate time constant.

For each parameter setting, a reference calcium spike was initiated with the standard E-like input. E-like or I-like inputs of the same magnitude used in the baseline PRC analysis were then delivered at 25 evenly spaced phases spanning 5% to 95% of the reference calcium-spike cycle. Calcium-spike onset and collapse were defined using the same voltage-crossing criterion as in the primary PRC analysis, and the effect of each input was quantified as the normalized shift in collapse time relative to the reference trajectory.

Calcium and M-current conductances were independently multiplied by values spanning 0.90 to 1.10 in 0.05 increments. Fig. S5A,B shows the excitatory and inhibitory PRCs, respectively, at baseline and after increasing or decreasing either conductance by 10% while holding the other at baseline. To summarize the full conductance grid, excitatory and inhibitory PRC shapes were compared with their baseline counterparts after mean-centering each curve and normalizing it to unit length. This comparison measured how closely the pattern of prolongation and shortening across input phases resembled the baseline pattern. For each curve, the similarity score was $(1 + r)/2$, where $r$ was the correlation with its baseline counterpart. Values near 1 indicate strong preservation of PRC shape relative to baseline, values near 0.5 indicate little systematic shape correspondence, and values near 0 indicate an approximately inverted shape. The resulting shape-similarity values were averaged across excitatory and inhibitory PRCs. All 25 conductance combinations produced a single reference plateau and valid excitatory and inhibitory PRCs. Mean shape similarity ranged from 0.820 to 1.000 across the grid (Fig. S5C).

To test sensitivity to M-gate kinetics, we held all conductances fixed and multiplied the M-gate time constant by 0.90, 0.95, 1.00, 1.05, or 1.10 at every voltage. We divided both the opening and closing rates by the same multiplier, preserving steady-state activation. In this reduced model, calcium activation follows voltage instantaneously and calcium inactivation is fixed at its resting value. At each setting, we referenced input phase and the change in plateau duration to that setting’s unperturbed plateau. Shortening or lengthening the M-gate time constant by 10% changed the reference plateau duration from 27.05 ms at baseline to 24.3 or 29.9 ms, respectively. Early inhibition and later excitation prolonged the plateau at all five settings (Fig. S5D–E). Mean curve similarity to baseline ranged from 0.99992 to 1.00000 (Fig. S5F).

The complementary tests of excitatory and inhibitory volley synchrony (Fig. S5G–H) are described in Section 7.

#### 15. Basal NMDA-spike calibration and structured basal-signal controls

Full L5PC model simulations were used as *in silico* validation of the basal NMDA-spike assays of Polsky et al.[28], who showed that closely spaced glutamatergic input to L5PC basal dendrites preferentially recruits local NMDA spikes and that these events can decode presynaptic bursts. First, local NMDA-spike recruitment was tested with a paired-pulse basal-branch assay modeled after the Polsky et al. protocol (Fig. S6A,B,D). The AMPA/NMDA synapse model from Polsky et al.[28] was inserted at the midpoint of basal branch 13, with no apical drive, no ongoing synaptic background, and no somatic noise current. AMPA conductance was disabled in this calibration assay. For Fig. S6A,B, maximal NMDA conductance was fixed at 16 nS. Two-pulse input sequences were tested across inter-pulse intervals of 5, 10, 15, 20, 30, 50, 75, 100, 150, and 200 ms. Local response features were measured from a window beginning at the first input pulse and ending 60 ms after the final pulse. Baseline dendritic voltage was the mean over the 20 ms preceding the first pulse. A local NMDA spike was detected when the dendritic response reached at least −20 mV, rose at least 15 mV above baseline, and spent a total of at least 5 ms above −40 mV during the response window. For Fig. S6D, we varied maximal NMDA conductance to find the lowest value that met these criteria at each inter-pulse interval and compared it with the threshold for a single pulse.

A second set of controls tested structured basal signals under an assay-specific noisy basal-background regime (Fig. S6C,E). The background regime was calibrated to place the cell in a depolarized but low-spiking state before signal onset. Structured basal signals were delivered through 16 contacts distributed along a single basal branch (branch 13). When both receptor components were enabled, each contact used maximal conductances of 0.75 nS for AMPA and 1.5 nS for NMDA, matching the values used by Polsky et al.[28] Each signal contact received a short train of three pulses. Conditions compared background alone, a short-interval AMPA/NMDA signal, a long-interval AMPA/NMDA signal, and a short-interval AMPA-only signal. Pulses were spaced 10 ms apart in the short-interval conditions and 100 ms apart in the long-interval condition.

For each of 15 trials per condition, baseline activity was measured in the 300 ms before nominal signal onset and responses were scored in the following 300 ms. To count a signal-driven local NMDA spike in Fig. S6E, the dendritic voltage had to meet the three criteria above, and the summed NMDA conductance across the signal contacts had to reach at least 30 nS during the response window. Fig. S6E reports the fraction of trials with a local NMDA spike, a somatic burst, or at least one somatic spike. For this assay, a somatic burst comprised at least two spikes with successive interspike intervals of 15 ms or less.
